# Mitochondria NAD^+^ transport couples metabolism to chromatin regulation and pluripotency exit

**DOI:** 10.64898/2026.12.15.774065

**Authors:** YiXuan Low, Emily Doherty, Eren Akademir, Ricardo Aramayo, Sigrid Verhelst, Amélie De Maesschalck, Maarten Dhaenens, Louise Fets, Michelle Percharde

## Abstract

Early embryos and stem cells remodel their metabolic networks during key developmental transitions, adapting to dynamically changing environments and energetic demands. However, how metabolic rewiring is mediated and contributes to large-scale epigenetic remodelling and cell identity are poorly understood. Here, we investigate the role of solute carrier (SLC) -mediated metabolite uptake and compartmentalisation in this metabolic–epigenetic interface. We perform an unbiased SLC CRISPR dropout screen in mouse embryonic stem cells (ESCs) and identify a subset of SLCs essential for naïve pluripotency. We observe a strong enrichment for mitochondrial- and endoplasmic reticulum-localised SLCs, suggesting that intracellular metabolite compartmentalisation could be as critical as, if not more than, the regulation of exogenous nutrient uptake. Focusing on the mitochondrial NAD⁺ (SLC25A51) and FAD^+^ (SLC25A32) transporter, we show that its loss impairs naïve ESC viability, disrupts mitochondrial respiration and leads to extensive TCA cycle rewiring. Remarkably, we discover that SLC25A51 loss also perturbs ESC nuclear metabolism, induces histone hyperacetylation, and triggers aberrant hypertranscription. Accordingly, SLC25A51 knockouts fail to downregulate naïve pluripotency factors and to exit pluripotency efficiently when induced to differentiate. Collectively, our findings reveal that select mitochondrial SLCs are rate-limiting to metabolism and viability in naïve ESCs, and that SLC25A51’s transport function is coupled to epigenetic programming that preserves a naïve chromatin state competent for differentiation.

## INTRODUCTION

Early mammalian development is coordinated by extensive transcriptional, epigenetic and metabolic reprogramming. These molecular processes are inextricably linked: perturbation of one molecular network often impinges on other pathways. This can result in a host of downstream effects that collectively affect developmental outcomes. The prevailing consensus has been that development and cell state transitions are mediated by transcriptional and epigenetic regulation, while metabolism is simply a response to changing bioenergetic and biosynthetic demands. In recent years however, there has been increased interest into whether metabolism can be directly involved in cell identity and cell fate transitions. Such crosstalk can be mediated by metabolic derivatives that function as substrates and co-factors for epigenetic modifications or signalling molecules. Indeed, recent studies have demonstrated that metabolite availability and flux can influence epigenetic changes and signalling events that are critical to the regulation of cell fate in development^1–6^ and cancer^7–9^.

In the context of early mouse development, dynamic rewiring of the metabolic networks and nutrient utilisation strategies for energy generation can be observed to coincide with key waves of transcriptional and epigenetic reprogramming post-fertilisation. Pluripotency – the ability of a cell to differentiate into all three embryonic germ layers – is a property that first emerges at around E3.5 in the mouse epiblast and persists until E8.0^10,11^. This dynamic continuum of pluripotent states is characterised by unique molecular and metabolic signatures^12,13^, and can be elegantly modelled *in vitro,* where embryonic stem cells (ESCs), epiblast-like cells (EpiLCs) and epiblast stem cells (EpiSCs) are close proxies for naïve (pre-implantation), formative (peri-implantation) and primed (post-implantation) pluripotent epiblasts respectively^14–16^. Studies have demonstrated that the abundances of TCA cycle intermediates such as α-ketoglutarate (α-KG) and glutamine function to regulate naïve pluripotency, in part through regulating the naïve epigenome^17–19^. Inhibition of glycolytic activity can also potentiate ESC differentiation^20^. While these studies emphasise that pluripotent transitions are coupled to dynamic metabolic rewiring, it is unclear whether the regulation of nutrient uptake and subcellular compartmentalisation contribute to the regulation of cell fate. Moreover, studies on metabolic-chromatin crosstalk have largely focused on directly modulating metabolite abundances or pathways. How nutrient uptake, removal and compartmentalisation are regulated and might act in this metabolic–epigenetic interface in development is unknown.

To this end, we focused on the role of solute carrier transporter proteins (SLCs). SLCs are the largest superfamily of transmembrane transporters encoded by the human genome, comprising of over 450 genes^21,22^. They transport diverse molecular substrates including carbohydrates, ions, amino acids and nucleosides. The role of SLCs has been studied in the contexts of specific organ (adult) physiology and cancer^22–29^, but the roles they play in development are not well known. Here, we have performed an unbiased SLC CRISPR dropout screen in naïve mouse ESCs to identify SLCs essential for naïve pluripotency maintenance and exit. We reveal that naive ESCs are particularly sensitive to the loss of mitochondrial SLCs. Focusing on SLC25A51 and SLC25A32, mitochondrial NAD^+^ and FAD^+^ importers respectively, we characterise their linked essential roles in naïve ESC metabolism, chromatin and cell fate. Our study uncovers a key requirement for metabolite compartmentalisation in pluripotency and early development, and demonstrates that specific SLCs can be a critical node between cellular metabolism and epigenetics.

## RESULTS

### SLC CRISPR dropout screen identifies pluripotency-specific SLCs

To investigate the potential instructive role of SLCs in pluripotency, we focused on naïve ESCs (2i/LIF culture)^14,30^ and their differentiation to epiblast-like cells (EpiLCs)^31^, which models the transition in the embryo from early pre-implantation to peri-implantation epiblast. In between these states exist ESCs cultured in fetal bovine serum (FBS) plus LIF (S/LIF), where cells reside in a metastable state between a naïve and more differentiated stage (Fig. 1A-D). We performed an SLC-focused CRISPR-Cas9 dropout screen using a library targeting 378 SLCs, with 6 single guide RNAs (sgRNAs) targeting each gene and 119 non-targeting controls (sgNTCs). Naïve ESCs cultured in 2i/LIF were transduced with the SLC guide library at a low multiplicity of infection (0.3) and at a coverage of 1000x, and gDNA samples from ESCs were collected and sequenced after 7 days selection, while EpiLCs were collected at 48h and 72h post-differentiation (Fig. 1E). sgRNAs specifically depleted at these time points target SLCs essential for ESC self-renewal/pluripotency or EpiLC specification, respectively. Principal component analysis (PCA) of the top 3 components revealed separation of samples by selection time as well as clustering of ESC samples away from EpiLC samples (Fig. S1A-B, Table S1). By comparing changes in sgRNA representation between ESCs and the sgRNA library, we identified the top essential SLCs in naive ESCs (Fig. 1F-G, Fig. S1C), as well as those further depleted in the EpiLC state (Fig. 1H-I, S1D-E). Hits showed high agreement between two independent screen repeats and were identified by multiple independent guides (Fig.1G,I). Moreover, the screen confirmed the requirement for *Slc25a1* and *Slc16a1*, two SLCs shown to be required in ESCs^32^ and early embryos^33^, respectively.

**Figure 1.**
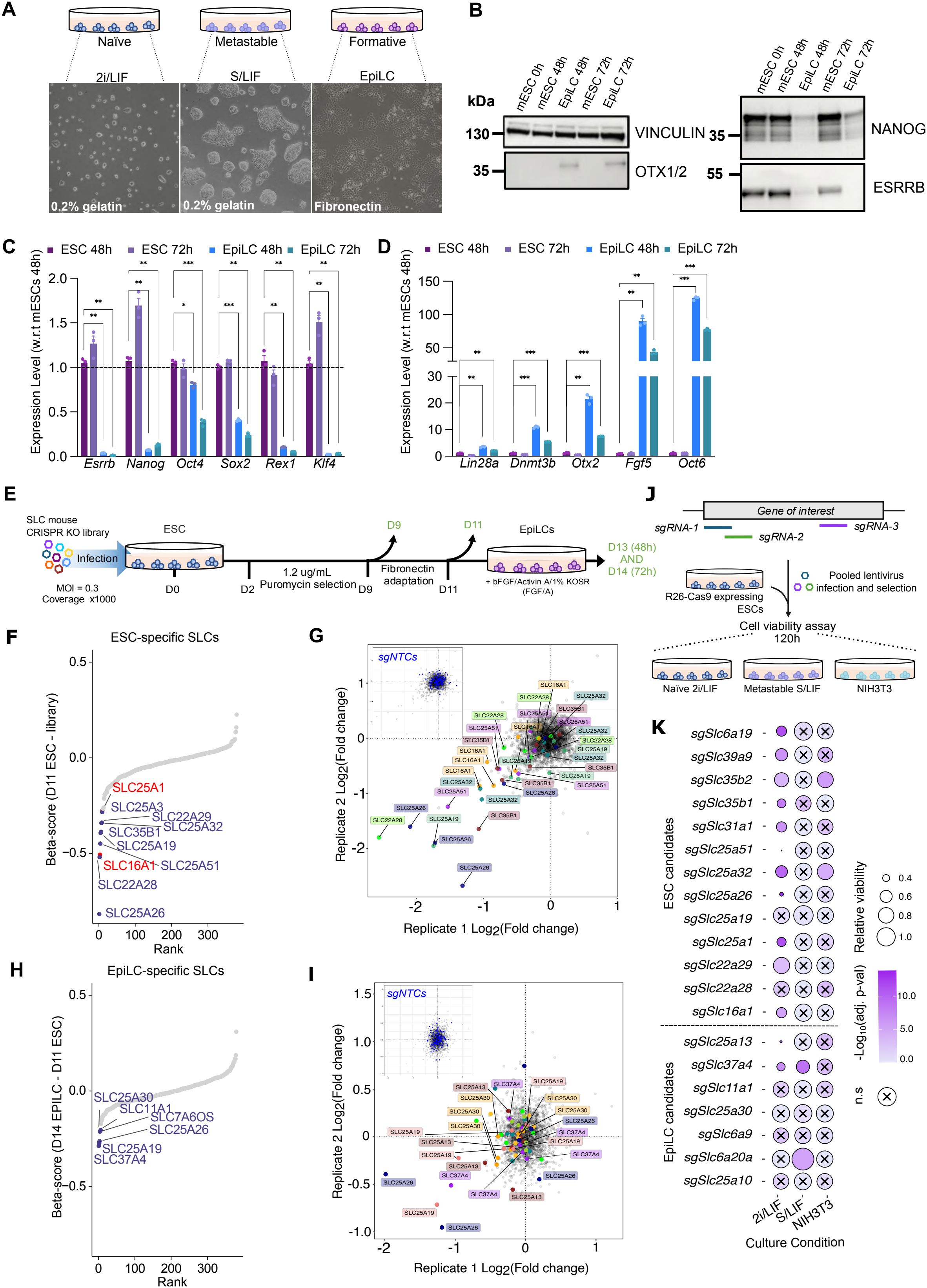
CRISPR dropout screen to identify pluripotency specific SLCs. **(A)** Brightfield images of ESCs under various culture conditions showing characteristic morphology of naïve ESCs (2i/LIF), metastable ESCs (S/LIF) and formative EpiLCs (FGF/A). These ESCs show expected expression of corresponding naïve and formative pluripotency markers at the **(B)** protein and **(C and D)** mRNA levels. In **(C)** and **(D)**, data are presented as mean ± sem. Comparisons were made relative to ESC 48h. N=3 experiments. Statistical significance was calculated with two-way ANOVA followed by Dunnett’s multiple comparisons test. **(E)** Schematic of CRISPR drop-out screen protocol. The SLC library was cloned into a lentiviral backbone that encodes both the *S.pyogenes Cas9* nuclease and the *sgRNA* scaffold^100^. Briefly, naïve ESCs were infected with the lentiviral library, at a MOI of 0.3. ESCs were allowed to recover for two days, before a week of puromycin selection to eliminate uninfected cell populations. Samples were collected during selection (D4), after selection (D9), after adaptation to fibronectin (D11), and 48 h and 72 h into ESC differentiation into EpiLCs (D13 and D14). Collection timepoints are highlighted in green. N=2 biological repeats. **(F)** Rank plot of SLCs in ESC samples. Labelled are the top 10 scoring hits. Highlighted in red are two known embryonic lethal SLCs. **(G)** Scatter plot of Log_2_(FC) of individual sgRNAs between screen replicates 1 and 2 shows reproducible depletion of multiple sgRNAs. The inset highlights the 119 sgNTCs in blue, all of which do not show significant changes. **(H)** Rank plot of SLCs in EpiLC (72h), calculated relative to scores in ESCs prior to differentiation. **(I)** Scatter plot of Log_2_(FC) of individual sgRNAs between screen repeats 1 and 2 shows depletion of multiple sgRNAs of the top SLC hits. The inset highlights the 119 sgNTCs in blue, all of which do not show significant changes. SLC KO CRISPR screen data is deposited at ENA, under the accession PRJEB107722**. (J)** Schematic for independent validation of top CRISPR hits. Briefly, 3 sgRNA*s* targeting each SLC were cloned into the Lentiguide-Puro plasmid and packaged into lentivirus at equimolar ratios. Lentivirus were transduced into Cas9-expressing ESCs. NIH3T3 were co-transduced with lentivirus containing the sgRNAs and Lenti-Cas9-Blasticidin constructs. Cell viability was determined after 120h of puromycin selection. **(K)** KO cell viability relative to sgNTC controls. N=3 biological replicates and statistical significance was calculated with two-way ANOVA followed by Dunnett’s multiple comparisons post hoc comparisons test.

To validate the top 20 SLC candidates chosen from ESCs and EpiLCs (Fig. S1C-D), we generated an independent ESC line constitutively expressing Cas9 from the *Rosa26* locus and transduced these ESCs with 3 new, independent sgRNAs per SLC (Fig. 1J, S2A-B). Consistent with our original CRISPR-Cas9 screen, independent SLC knockouts (KOs) induced strong viability defects in naïve ESCs compared to sgNTCs, while loss of EpiLC-specific SLC candidates showed a small to negligible viability defect in naïve ESCs, as expected (Fig.1K, S2C, D). Interestingly, the requirement for nearly all top SLCs is largely specific to naive ESCs, as targeting them in S/LIF ESCs or in the fibroblast line, NIH3T3, had little/no effect (Fig. 1K and S2E-H), despite similar selection efficiencies (Fig. S2C and F) and broadly similar RNA expression patterns (Fig. S2H). This suggests that the requirement for top candidate SLCs appears to be much higher in naïve pluripotency, compared to more differentiated cell states. For the rest of the study, we decided to focus on ESC-specific candidates.

### SLC25A32 and SLC25a51 are required in naïve ESCs

We noted that the top candidate SLCs transport a broad variety of metabolites (Fig. S1C-D). This suggests that, at least for SLCs with family members that can transport the same substrates, the candidate SLCs identified are non-redundant. We observed that despite plasma membrane SLCs being the most abundant in the genome, essential SLCs candidates are enriched for mitochondria and ER localisation (Fig. 2A-B). These findings suggest that SLC-mediated metabolite compartmentalisation within these organelles might be particularly important in naïve pluripotency. We chose to focus on two mitochondria-localised SLCs, a tetrahydrofolate/FAD+ importer, SLC25A32^34–36^, and the NAD^+^ importer, SLC25A51^37–39^ (Fig. 2C). Both SLC25A32 and SLC25A51 import co-factors that are involved in TCA cycle and oxidative phosphorylation (OXPHOS) to support the generation of metabolic intermediates and energy in cells. Moreover, these two factors were suggested to perform related functions in cancer cells as revealed by co-essentiality analysis of SLC25A51 across DepMap cancer datasets^40^ and a negative selection CRISPR-Cas9 screen^37^. We first validated the efficacy and specificity of SLC25A32 and SLC25A51 CRISPR transductions, which led to a loss of these SLC proteins in both 2i/LIF and S/LIF ESC cultures (Fig. 2D-E and Fig. S3A-B). Unlike in cancer cells, we found that targeting either SLC25A51 or SLC25A32 individually compromised naïve ESC viability, suggesting non-redundant functions (Fig. 1K, 2F-H)^37,38^. Individual *Slc25a32/Slc25a51* KOs also significantly reduced naïve ESC self-renewal, leading to fewer and smaller undifferentiated ESC colonies, with little difference in S/LIF conditions (Fig. 2F-G). Knocking out both SLC25A32 and SLC25A51 did not lead to any further additive viability defect (Fig. 2H). Knocking out either gene in the NIH3T3 resulted in mild, insignificant viability defects (Fig. S2F-G). These data confirm that SLC25A32 and SLC25A51 are required for naïve ESC self-renewal.

**Figure 2.**
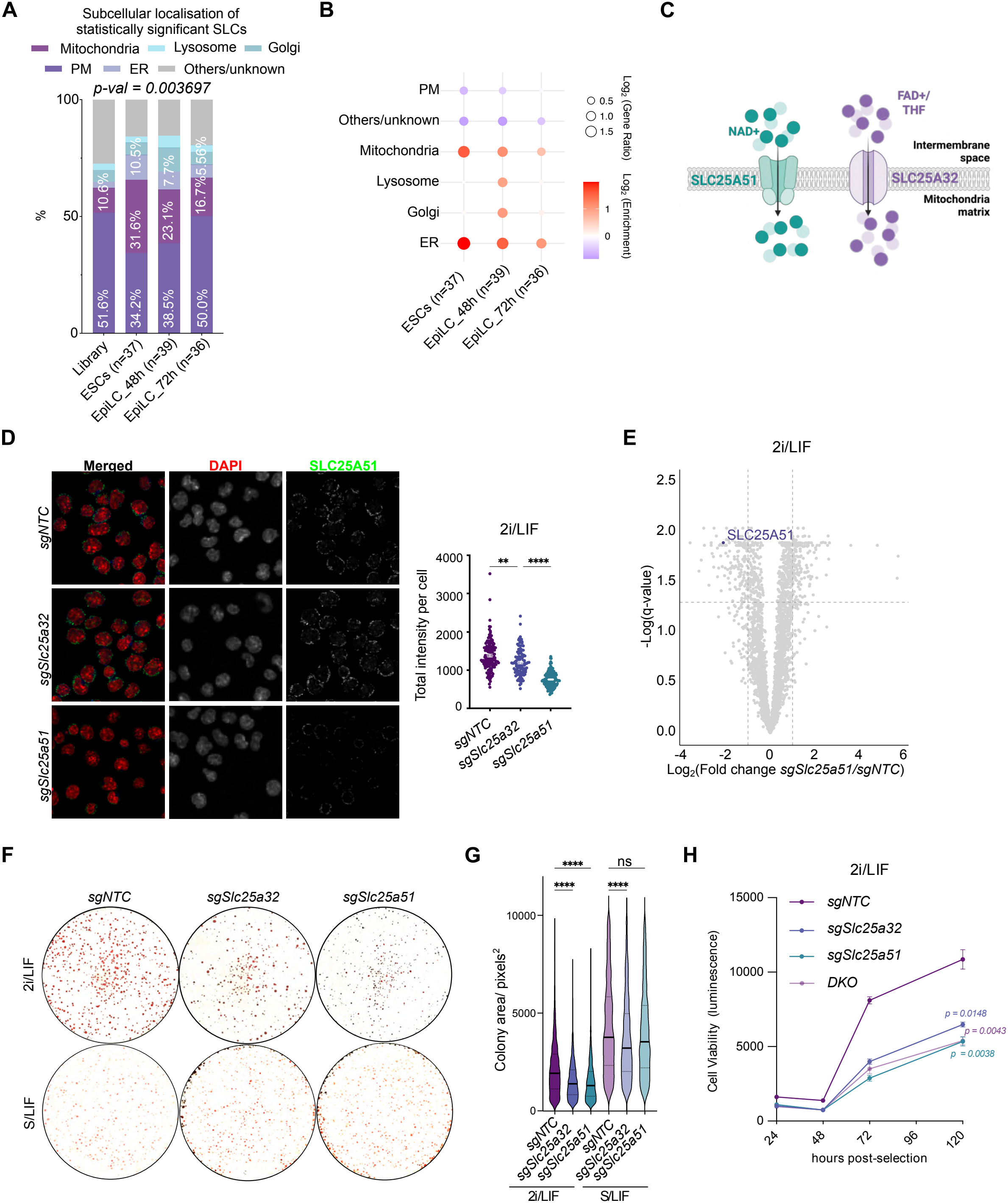
SLC25A32 and SLC25A51 loss compromises naïve ESC viability. **(A)** SLC localisation enrichment plot shows more than expected mitochondria and ER-localised SLC hits across all conditions. Statistically significant SLC hits (adj. p-value < 0.05) were compared against the SLC CRISPR KO library, wherein the proportion of *sgRNAs* targeting SLCs on each biological membrane was annotated using the human SLC ontology^113^. Statistical significance was determined by a two-sided Fishers exact test (p-value = 0.003697). **(B)** Enrichment analysis revealed that Mitochondria- and ER-localised SLCs are the main drivers of significance. Gene Ratio refers to the proportion of genes in the cell state that is enriched for SLCs on the biological membrane. **(C)** Schematic of SLC25A32 and SLC25A51 localisations and functions. Both SLC25A32 and SLC25A51 are localised on the IMM and import crucial co-factors/substrates into the mitochondria. **(D)** Representative immunofluorescence images, and **(E)** proteomics on bulk ESCs, validating the high efficiency of lentiviral based sgSlc25a51 KO protocol. For **(D)**, data presented is representative of N=3 biological repeats, with at least 100 cells per replicate. For **(E)**, N=6 biological replicates. **(F)** Representative alkaline phosphatase (AP) staining images demonstrate that the KOs of candidate SLCs resulted in fewer colony numbers and **(G)** reduced colony sizes in 2i/LIF, but not S/LIF condition. Statistical significance was calculated with two-way ANOVA followed by Dunnett’s multiple comparisons test. N=3 experiments, with 3 biological replicates per condition per repeat. **(H)** Cell viability of control sgNTCs, sgSlc25a32, sgSlc25a51 and double knockouts (DKO, sgSlc25a32 and sgSlc25a51) over time in 2i/LIF ESCs. No additive viability effect is observed in DKOs. Data for one experiment is plotted as mean ± sem. All viability experiments were repeated three times, each with 3-4 biological replicates. Statistical significance at 120h was calculated with two-way ANOVA followed by Dunnett’s multiple comparisons test.

To assess whether the differences in ESC viability when cultured in S/LIF versus 2i/LIF are simply due to the compensation of missing metabolites by FBS in S/LIF, we performed sgRNA transductions in ESCs adapted to serum plus 2i/LIF (S/2iLIF), a condition that transcriptionally mimics the naïve 2i/LIF state (Fig. 3A)^41^. Strikingly, sgSlc25a51 and sgSlc25a32 in S/2iLIF phenocopied the viability defect observed in 2i/LIF (Fig. 3B), despite the presence of serum. At the protein level, SLC25A51 is more highly expressed in naïve ESCs than in S/LIF ESCs (Fig. 3C), together suggesting that the naïve pluripotent state is particularly sensitive to loss of mitochondrial SLC25A51 and SLC25A32. To demonstrate this unequivocably, we performed sgSlc25a32 and sgSlc25a51 CRISPR transductions in ESCs cultured in S/LIF to try and generate stable KO clones (Fig. 3D and S4A). Homozygous *Slc25a51* KO ESCs displayed a similar morphology and slightly slower growth rate than wild-type (WT) clones in S/LIF (Fig. 3E), consistent with acute depletion experiments (Fig. 1K). However, homozygous *Slc25a51* KO ESCs rapidly lost viability and self-renewal capacity when transitioned to 2i/LIF (Fig. 3F). In agreement, no homozygous *Slc25a51* KO clones could be recovered from CRISPR transductions performed directly in 2i/LIF conditions (data not shown). Together, this reaffirms the specific essentiality of SLC25A51 in naïve pluripotency, and importantly, indicates that intrinsic differences in metabolic requirements occur at very fine scales along the pluripotency spectrum.

**Figure 3.**
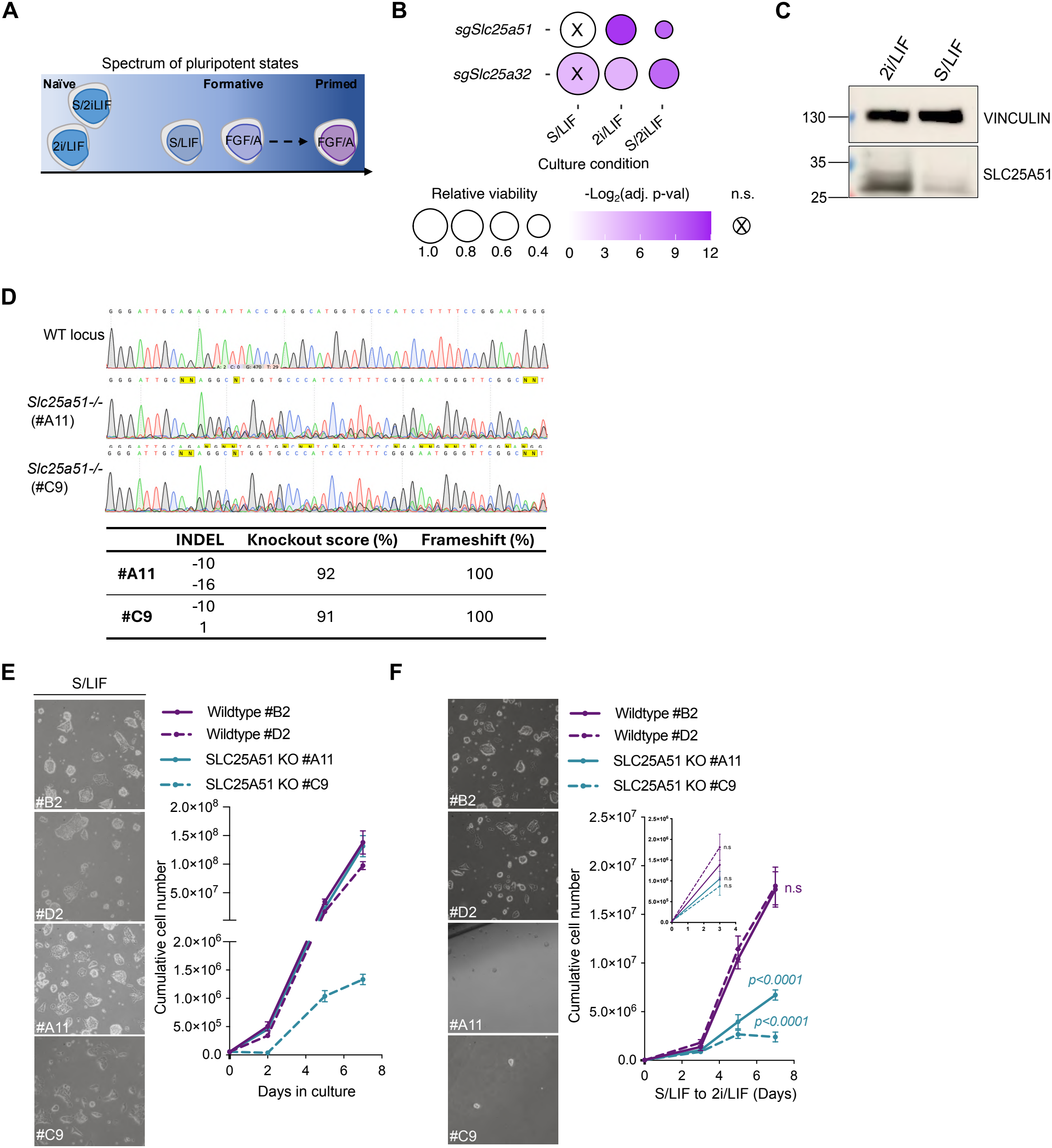
SLC25A51 is essential in naïve ESCs and mouse embryos. **(A)** Graphical representation of the *in vivo* pluripotency spectrum and the respective *in vitro* ESC culture condition proxies. **(B)** Viability of KO ESCs with respect to sgNTC controls. Upon SLC25A32 or SLC25A51 loss, naïve ESCs cultured under S/2iLIF (15% FBS + 2i/LIF) show a similar viability defect to 2i/LIF ESCs, despite the presence of serum. N=3 biological replicates, representative of N=2 experiments. **(C)** Western blot analysis of SLC25A51 protein suggests slight differences protein expression between S/LIF and 2i/LIF ESCs, representative of 2 experiments. **(D)** (TOP) Screenshot of Sanger sequencing chromatograms of region around *sgRNA* PAM recognition site confirming INDELS in homozygous *Slc25a51* KO clones #A11 and #C9. (BOTTOM) Summary of DECODR analysis validating gene editing efficiency in #A11 and #C9. **(E)** Growth curve of *Slc25a51* KOs clones in S/LIF. Stable KOs cultured under S/LIF show a slight defect in proliferation but can attain confluency. **(F)** Growth curve of *Slc25a51* KO clones upon transition to 2i/LIF. For **(E)** and **(F)**, data are presented as mean ± sem. N=3 independent experiments, with 3 biological replicates per condition per repeat. Statistical significance was calculated via two-way ANOVA, comparing each sample within every timepoint to Wildtype #B2 control.

### SLC25A32/51 loss leads to the rewiring of energy metabolism and TCA cycle

We next explored the functions of SLC25A51 and SLC25A32 in ESCs. In mice, SLC25A51 is believed to be the only mitochondrial NAD importer^42^, and in agreement, we observed a significantly reduced mitochondrial NAD/NADH ratio upon *Slc25a51* targeting in ESCs (Fig. 4A). NAD^+^ and FAD^+^ are essential for mitochondrial respiration (Fig. 4B), and consistently, the loss of these SLCs induced a significant defect in oxidative respiration (Fig. 4C and Fig.S5). *Slc25a51* KO ESCs in particular are unable to respire above an already-compromised basal respiration rate (Fig. S5A-B). Consistent with a milder phenotype compared to *Slc25a51* KO ESCs (Fig. 1K, 2F-H and 3B), *Slc25a32* KOs also showed a significant, but less striking, decrease in NAD/NADH ratio and respiratory defect when compared to sgNTCs ESCs (Fig. 4A-C) -likely a consequence of reduced TCA cycle activity. Interestingly, mitochondrial NAD/NADH ratios are much lower in S/LIF ESCs and substantially less impacted by SLC25A51 loss (Fig. 4A). These data suggest that a high mitochondrial NAD^+^ content is less of a requirement in this state, consistent with a lower fatty acid oxidation and TCA cycle activity than in naive ESCs^43,44^, both of which consume substantial amounts of NAD^+^ and FAD^+^. A reduced requirement for mitochondria NAD^+^/FAD^+^ in S/LIF ESCs may thus explain the milder phenotype observed in comparison to naïve ESCs (Fig. 4A-C).

**Figure 4.**
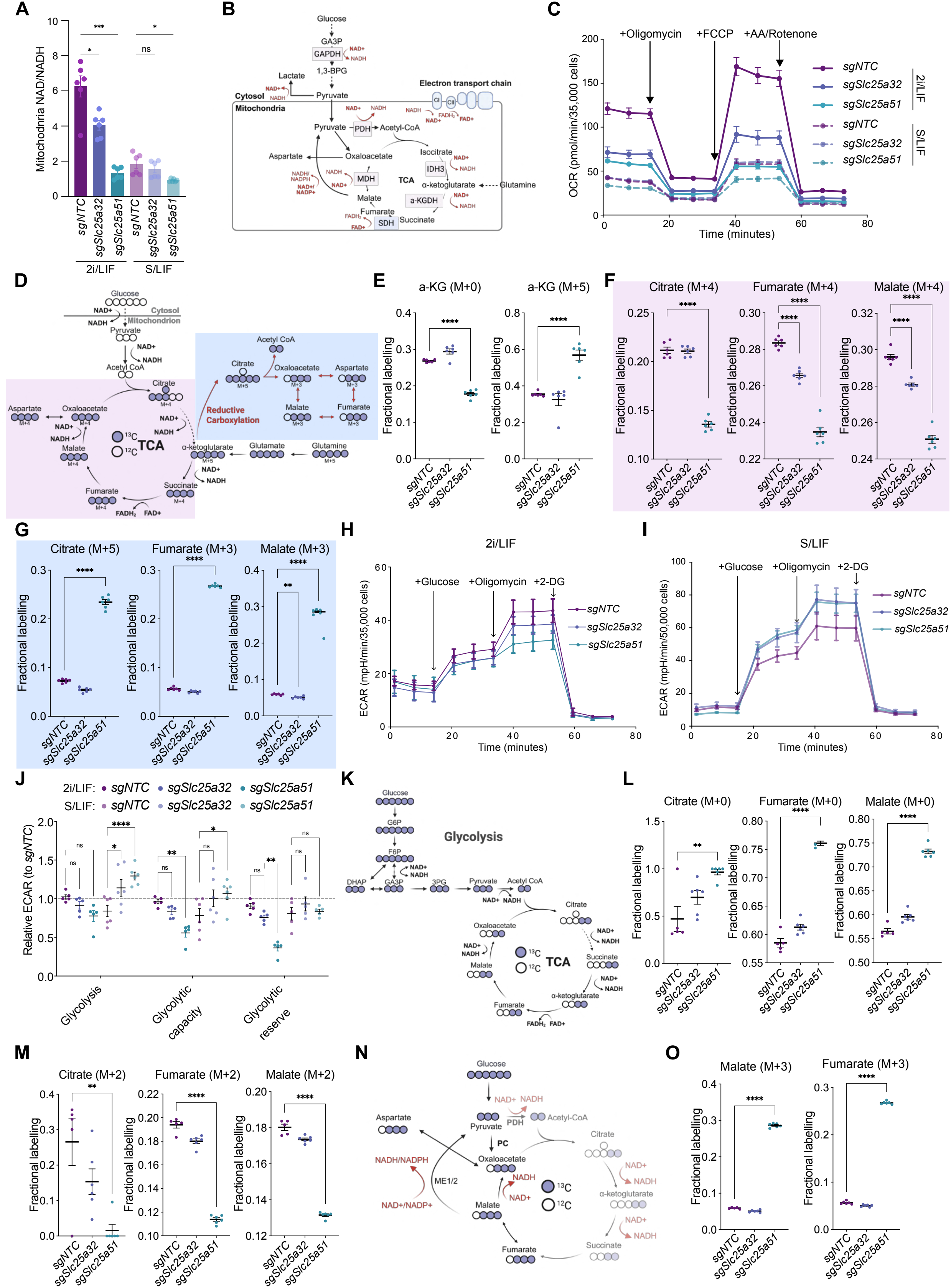
SLC25A51 loss leads to widespread defects in energy metabolism and TCA cycle. **(A)** Mitochondria NAD/NADH ratios following mitochondria isolation, quantification using NAD/NADH-glo^TM^ assay from Promega. The data shown are mean ± sem, N=2 biological repeats, each with N=3 biological replicates. Statistical significance was calculated with two-way ANOVA followed by Dunnett’s multiple comparisons test. **(B)** Schematic depiction of NAD^+^ and FAD^+^-utilising steps in glycolysis and TCA cycle. **(C)** Mitochondria stress test. At time points indicated, modulators of the ETC were added to 2i/LIF or S/LIF cells, and the changes in oxygen consumption were measured. Data are shown as mean ± sem, N= 3-4 biological replicates of a representative of N=4 experiments. **(H)** Schematic representation of labelling of TCA cycle (first cycle) and associated metabolites derived from ^13^C_5_[U-Gln] glutamine anaplerosis. **(E)** Fractional contribution of (LEFT) non-glutamine carbon sources (M+0) and (RIGHT) glutamine to α-KG (M+5). **(F)** M+4 isotopologue ratios of TCA cycle intermediates citrate, fumarate and malate. **(G)** M+3 isotopologue ratios of TCA cycle intermediates citrate, fumarate and malate. **(H and I)** Glycolytic stress test for 2i/LIF and S/LIF cells respectively. At time points indicated, modulators of the ETC were added to the cells, and the changes in oxygen consumption were measured. N= 3-4 biological replicates of a representative of N=4 experiments. **(J)** Relative rates of glycolysis, glycolytic capacity and glycolytic reserve. Data is plotted relative to respective 2i/LIF and S/LIF sgNTC controls. **(K)** Schematic representation of labelling of glycolytic intermediates and TCA associated metabolites (first cycle) derived from the ^13^C_6_[U-Glc]. **(L)** Unlabelled (M+0) and **(M)** M+2 isotopologue ratios of TCA cycle intermediates citrate, fumarate and Malate. **(N)** Schematic showing the contribution of glucose-derived carbons to TCA intermediates via pyruvate carboxylase (PC). **(O)** M+3 isotopologue ratios of malate and fumarate. For **(D) to (I)** and **(K) to (O),** data shown are mean ± sem of 3-6 biological replicates per repeat, representative of 2 experiments. Statistical significance was determined by one-way ANOVA with Šidák’s multiple comparisons test, relative to sgNTC. AA: Antimycin A; FCCP: carbonyl cyanide 4-(trifluoromethoxy)phenylhydrazone; OCR: oxygen consumption rate; 2-DG : 2-deoxy-D-glucose; ECAR: Extracellular acidification rate.

Often, mitochondrial dysfunction is linked to defects in mitochondria structure and load. *Slc25a51* KO ESCs showed a slight but significant increase in mitochondria load (Fig. S6A-B), while mitochondria membrane potential was marginally affected (Fig. S6C-D). We next investigated ultrastructural changes to mitochondria with Transmission Electron Microscopy (TEM). Expectedly, control (sgNTC) naïve ESCs contain mitochondria of mixed morphology, even within single cells^45,46^ (Fig. S6E-G, N). *Slc25a32* KOs showed a similar distribution of mixed mitochondria morphology (Fig. S6H-J and N). A significantly larger proportion of mitochondria in *Slc25a51* KOs had disorganised and swollen cristae, suggesting that SLC25A51 loss also affects mitochondria structure in naïve ESCs (Fig. S6K--N). This contrasts with SLC25A51 loss in cancer cells, where no mitochondria structure changes have been observed^37,38^. Together, these data reveal an essential role for SLC25A51 in mitochondrial biology and respiration, which cannot be compensated for in naïve ESCs.

To determine the effect of SLC25A51/32 loss on major metabolic pathways, we next traced the incorporation of uniformly labelled Glucose ([U-^13^C]Glc) and Glutamine ([U-^13^C]Gln) (Supplementary Table 3). Glutamine is typically used oxidatively through the TCA cycle, generating M+4 isotopologues of citrate, aspartate, fumarate and malate. Under reducing conditions however, glutamine may alternatively be metabolised via the reductive carboxylation pathway (RC), generating M+5 citrate and M+3 aspartate, malate and fumarate^47^ (Fig. 4D). *Slc25a51* KO ESCs, not *Slc25a32* KOs, led to an increased contribution of glutamine to the TCA cycle intermediate, α-KG (Fig. 4E). Correspondingly, *Slc25a51* KOs showed a decrease in the fraction of intermediates derived from oxidative TCA and increased proportion generated via RC (Fig. 4F-G), suggesting that SLC25A51 is required to sustain oxidative TCA. In agreement with the milder defects to mitochondria respiration (Fig. 4C), *Slc25a32* KOs displayed a partial reduction in glutamine incorporation into the oxidative TCA (Fig. 4F), and no compensatory increase in RC (Fig. 4G). These observations indicate that upon SLC25A51 loss, ESCs upregulate glutamine anaplerosis in response to severe TCA cycle impairment, possibly to enable RC to replenish TCA intermediates, which showed small but insignificant difference in abundances to sgNTC (Fig. S7A). The decrease in oxidative TCA metabolites also implies that NAD^+^ import by SLC25A51, rather than the availability of TCA enzymes and intermediates, is necessary for the proper functioning of the TCA cycle in naïve ESCs.

### SLC25A51 loss induces defects in glycolysis

In cancer cells, the effects of SLC25A51 deficiency can be mitigated by a compensatory increase in glycolysis^48^ – itself an NAD^+^ dependent process. However, we found that *Slc25a51* KOs also showed a significant reduction in glycolytic rate (Fig. 4H and S7B), albeit less severe than the mitochondrial respiratory defects (Fig. 4C and S5). Interestingly, we observed that S/LIF ESCs do upregulate glycolysis upon SLC25A32 or SLC25A51 loss, in contrast to naïve ESCs (Fig. 4I-J and S7C) suggesting increased metabolic flexibility to compensate for TCA defects. In [U-^13^C]Glc labelling experiments (Fig. 4K and Table S2), *Slc25a51* KOs exhibited an increase in the fraction of non-glucose carbons (M+0 isotopologue) and decrease in glucose (M+2 isotopologue) contributions to the formation of TCA intermediates (Fig. 4L-M, S7D-F), consistent with the observed switch to increased glutamine utilisation (Fig. 4E-G). Notably, pyruvate was unable to be metabolised through pyruvate dehydrogenase (PDH), an NAD^+^ dependent reaction (Fig. 4N-O), instead generating M+3 TCA intermediates catalysed by pyruvate carboxylate (PC, Fig. 4O). Together, our results indicate that loss of SLC25A51 induces a metabolic switch in naïve ESCs to depend on glycolytic and TCA pathways with a reduced reliance on NAD^+^. Ultimately, however, the severe viability defect suggests that such compensatory pathways are not sufficient to support naïve ESC mitochondria metabolism, growth and self-renewal.

### SLC25A51 loss compromises naïve ESC chromatin status

Over 300 proteins rely on NAD^+^ for their activity, positioning NAD^+^ as a potential metabolic sensor to maintain cellular homeostasis. Indeed, beyond metabolic regulation, NAD^+^ fluctuations have been implicated in ageing, chromatin remodelling, mitophagy, and genomic stability^49–52^. For instance, NAD^+^ is required for the protein and histone deacetylation activity of Sirtuins (SIRTs)^50^, which are themselves known to be important in pluripotency^53,54^. We found that although overall cellular NAD/NADH ratios increase because of SLC25A51 loss (Fig. 5A), the absolute levels of NAD^+^ are significantly lower (Fig. 5B-C). This is not due to NAD^+^ conversion into NADP+ (Nicotinamide Adenine Dinucleotide Phosphate, Fig. S8A-C) and is not accompanied by changes in epigenetic metabolites Acetyl-CoA, S-adenosylmethionine (SAM) or S-adenosylhomocysteine (SAH, Fig.S8D-F and Table S3). We therefore investigated potential epigenetic changes because of SLC25A51 loss and reduced NAD^+^ abundance. Acetylated H3 (H3Ac) was significantly elevated in *Slc25a51* KO ESCs (Fig. 5D), despite constant histone H3 abundance (Fig. S9A), suggesting a decrease in SIRT-dependent de-acetylation. Using histone post-translational mass-spectrometry analysis, we discovered that elevated H3Ac likely stems from H3K27Ac enrichment, which was significantly increased upon SLC25A51 loss (Fig. 5E-F and Table S4). In agreement with the intermediate phenotypes seen in *Slc25a32* KO ESCs, total H3Ac was only mildly increased, with no significant changes in specific histone PTM abundance detected (Fig. 5D, S9B). Additionally, *Slc25a51* KO ESC chromatin was enriched for H3K27Me3 and a depletion of H1 linker histones (Fig. 5E-F and S9C). These marks are involved in pluripotency gene expression^55–58^, restriction of lineage-associated gene expression^59^ and exit from naïve pluripotency^58,60,61^, and are indeed more abundant in ESCs cultured in 2i/LIF than S/LIF (Fig. S9D). Altogether, the results reveal that SLC25A51 absence leads to significant chromatin rewiring towards a more naïve, active state.

**Figure 5.**
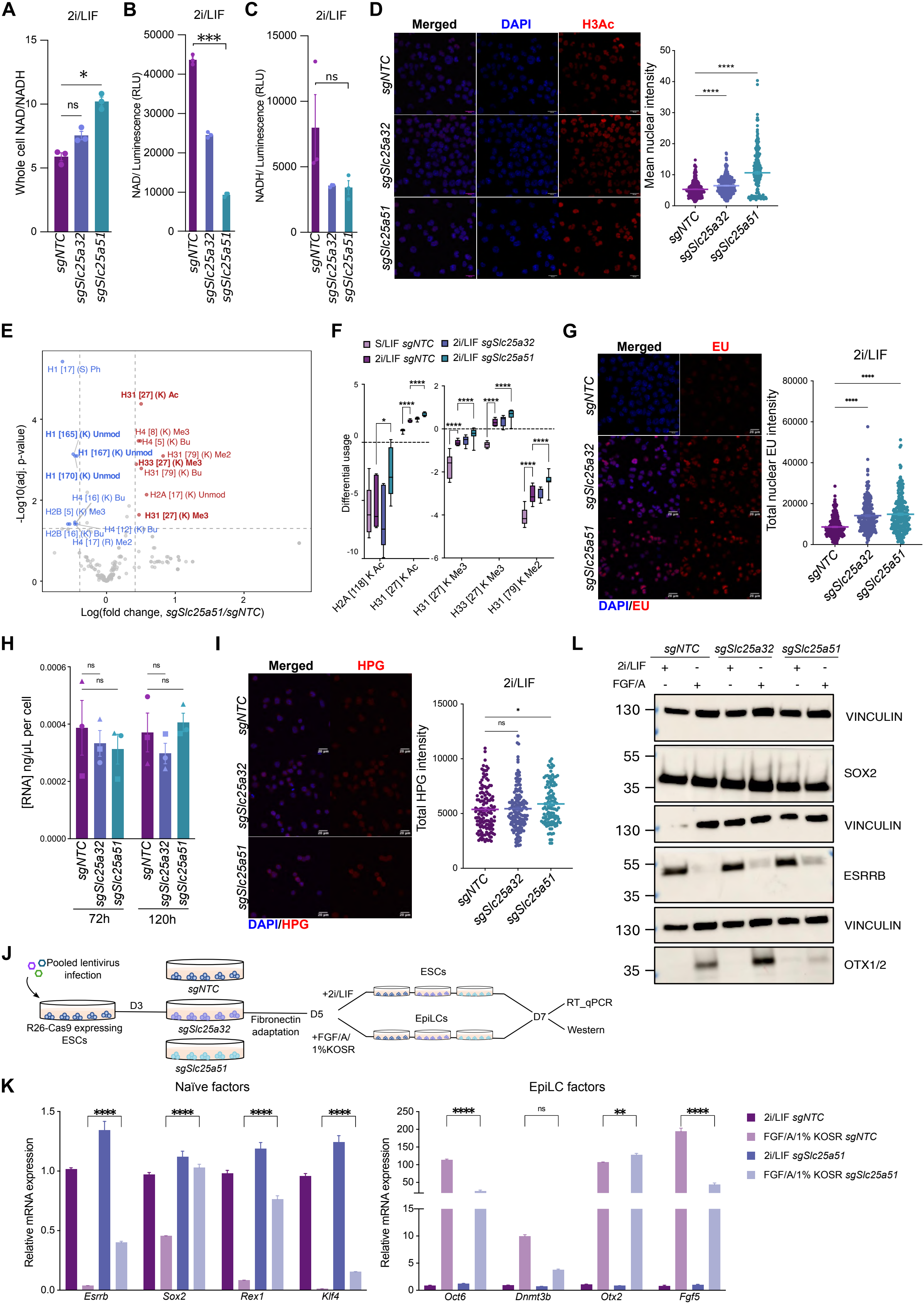
SLC25A51 loss compromises naïve chromatin status and cell fate programme. **(A)** Whole cell NAD/NADH quantification using the NAD/NADH-glo^TM^ assay upon SLC25A51 KO in 2i/LIF naïve ESCs. Shown are N=3 biological replicates, representative of N=3 experiments. **(B)** and **(C)** Raw luminescence readings of NAD^+^ and NADH species respectively. **(D)** (LEFT) Representative H3Ac immunofluorescence images and (RIGHT) quantification showing H3 hyperacetylation in SLC25A51 KOs. Data representative of N=3 experiments, each with at least 100 cells per condition quantified. **(E)** Differential histone usage analysis between sgSlc25a51 KO and sgNTC, Adjusted p-value < 0.05 and Log_2_(Foldchange) > 0.5. Colour-coding: grey–statistically insignificant modifications; blue– lower usage in sgSlc25a51 KO; red–higher usage in sgSlc25a51 KO. **(F)** Graphical representation of statistically significant histone acetylation and methylation modifications respectively. For **(E)** and **(F)**, data is deposited under at PRIDE, under the accession PXD074085**. (G)** Representative immunofluorescence images and quantification of nascent transcription by Click-IT EU assay in 2i/LIF ESCs. Data presented is representative of N=3 biological repeats. N=3 biological replicates, with at least 100 cells per condition. **(H)** RNA quantification by Qubit showed no significant difference in total RNA abundance across all conditions, data from N=3 biological repeats. **(I)** Representative immunofluorescence images and quantification of nascent translation by Click-IT HPG assay in 2i/LIF ESCs. Data presented is representative of N=3 biological repeats. N=3 biological replicates, with at least 100 cells per condition. **(J)** Experimental set-up for ESC differentiation into EpiLCs upon SLC KOs. Cas9-expressing ESCs were infected with pooled lentivirus sgNTC, sgSlc25a32 or sgSlc25a51. Cells were selected for 3 days and split onto fibronectin-coated plates for 2 more days of selection. On day 5, cells were split into either ESC maintenance media (+2i/LIF) or into EpiLC differentiation media (+FGF/A). 2 days post-differentiation, cells were harvested for RT-qPCR and western blot. **(K)** RT-qPCR quantifications of the expression of a panel of naïve and formative pluripotency markers. The data are plotted as mean ± sem of N=3 biological replicates, representative of N=2 experiments. Statistical testing was performed with a one-way ANOVA (Kruskal-Wallis test). **(L)** Western blots of general (SOX2), naïve (ESRRB) and formative (OTX1/2) pluripotency markers confirm that sgSlc25a51 KOs show defects in downregulating ESRRB and upregulating OTX1/2, representative of N=2 experiments. For **(G)** and **(I)**, data are representative of N=3 experiments and at least 100 cells per condition were quantified.

### SLC25A51 is required for exit from naïve pluripotency

The observed enrichment of histone signatures associated with active, naïve ESC chromatin led us to investigate a potential effect on transcription and cell fate. Many stem cell populations are known to be already in a state of hypertranscription – global transcriptome elevation – which generates biomass to fuel rapid proliferation and cell division^58,62,63^. Profiling of newly synthesised RNA via 5-ethynyluridine (EU) incorporation revealed a significant, further upregulation of nascent transcription upon SLC25A51/32 depletion (Fig. 5G, S10A-B). Surprisingly, this was not accompanied by a global increase in mature RNA abundance (Fig. 5H) or substantial increase in nascent translation (Fig. 5I), suggesting that globally, ESCs try to compensate for an increase in aberrant nascent hypertranscription upon SLC25A51 loss. We observed similar hypertranscription, but no corresponding increase in nascent translation in S/LIF KOs (Fig. S10C-D).

Given the rewiring of ESC chromatin to a more naïve-like state and upregulation of global nascent transcription, we investigated whether SLC25A51 loss and disruption of global NAD^+^ levels would specifically reinforce the naïve pluripotency network and affect differentiation. Positive alkaline phosphatase staining in *Slc25a51* KOs (Fig. 2G) indicates that SLC25A51 is required for ESC viability but not an undifferentiated state *per se*. We tested differentiation into the formative, EpiLC state (Fig. 1B-D, 5J) upon the loss of SLC25A51. In undifferentiated naïve ESCs, several pluripotency factors showed increased expression in *Slc25a51* KO ESCs, with a significant disruption to the attenuation of the naïve pluripotency network upon EpiLC conversion (Fig.5K-L). Correspondingly, the upregulation of formative markers, including OTX2, was also dampened at the protein level (Fig. 5L), phenocopied partially in *Slc25a32* KO ESCs (Fig. 5L). Altogether our results reveal that defective NAD^+^ compartmentalisation upon SLC25A51 loss has wide-ranging effects on naïve ESC metabolism, chromatin, and differentiation capacity, partially phenocopied by the TCA defects induced upon SLC25A32 ablation. These findings underscore the importance of SLC-mediated metabolite compartmentalisation in early development.

## DISCUSSION

Transporters regulate the trafficking of essential small molecule substrates including ions, vitamins, amino acids and carbohydrates, and this function is critical to cellular homeostasis. Thus, SLCs can be viewed as the metabolic gatekeepers of the cell. Studies published thus far on the metabolic underpinnings of pluripotency have demonstrated that indeed, metabolic alterations have ramifications on the pluripotent cell epigenome and identity. Two key aspects that have been overlooked are the intra-organelle regulation of metabolite levels, and whether metabolite transport and compartmentalisation are rate-limiting nodes in the metabolic-epigenetic axis. Supporting these possibilities are studies demonstrating that specific SLCs are critical in the maintenance of ESC self-renewal and pluripotency^32,64–66^. However, a systematic analysis of SLCs essential in a developmental context has not been undertaken.

Here, we reveal that naïve pluripotent ESCs require a specific subset of SLCs. Notably, the top SLC hits are enriched for mitochondria- and ER-localisation, not plasma membrane. The specific enrichment of mitochondria in the context of naïve pluripotency is interesting and supports studies that have established the importance of mitochondria metabolism, signalling and structure in embryonic pluripotency and differentiation^67–71^. Future work should also interrogate the function of ER-localised SLCs in pluripotent cells, of which much less is known. In contrast, the lack of enriched plasma membrane hits likely reflects non-SLC or redundant mechanisms to import substrates into the cell. The uptake of exogenous proteins via micropinocytosis to supply amino acids in naïve ESCs is one such example^72^. The nutrient-rich ESC culture medium may also mitigate inefficient nutrient import and support viability when a particular SLC is lost. Overall, the enrichment of organelle-specific SLCs in both ESCs and EpiLCs suggests that compartment-specific metabolism is fundamental to the regulation of pluripotency and warrants further study.

As well as underscoring SLC importance in naïve ESCs, our results indicate that SLC requirement changes along the pluripotency spectrum. This is in line with studies highlighting the importance of changing amino acid uptake strategies in regulating pluripotent cell identity. It has been demonstrated that naive ESCs rely on macropinocytosis to meet amino acid demands^72^. Supporting this, of the top ESC essential SLC candidates identified from our screen, only one (SLC6A19) transports amino acids (Fig. S1C). In contrast, we observed that multiple plasma membrane amino acid transporters (SLC6A20A, SLC6A9 and SLC25A13) are essential for differentiation into EpiLCs (Fig. S1D). Notably, SLC6A20A is involved in proline uptake, in line with evidence that proline promotes ESC exit from naïve pluripotency^73–75^. It will be interesting in future studies to investigate the function of these and other SLCs in formative pluripotency, as well as in later stages of development such as in EpiSCs or even adult stem cells.

We chose two mitochondria-localised SLCs, SLC25A32 and SLC25A51, for further mechanistic study. The exact transport function of SLC25A32 is not well elucidated, but it is generally thought to import tetrahydrofolate (THF) and/or flavin adenine dinucleotide (FAD+)^34^. FAD+ is a redox co-factor essential to the functioning of flavoenzymes involved in oxidative reactions including mitochondrial fatty acid oxidation, TCA cycle and ETC. SLC25A32 has been shown to be upregulated in multiple cancer cell types of different origins and is associated with reduced patient survival rates^76–78^. In the context of development, it is known that *Slc25a32*-null embryos die by E12.5 due to neural tube defects (NTDs)^35,36^. Recently, multiple patients with a severe neuromuscular phenotype were determined to harbour homozygous mutations for SLC25A32, further suggesting that while SLC25A32 is important for context specific cellular function, it is not absolutely necessary for viability^36,79^. Indeed, we could isolate *Slc25a32*-null but not *Slc25a51-*null clones in naïve ESC conditions. However, unlike *Slc25a51* KOs, we did not observe any change in specific histone PTM usage. The respiratory defects suggest that FAD+ import by SLC25A32 is one limiting factor for mitochondria respiration, but that its transport function likely does not widely affect the chromatin status of naïve ESCs.

NAD(H) levels regulate major cellular pathways ranging from metabolism, DNA repair, chromatin remodelling, immune sensing to senescence^49,51,80–82^. In the context of stem cells, NAD^+^ has been shown to be essential in self-renewal, ageing and homeostasis^83–86^. Despite the importance of NAD^+^ in diverse cellular processes, the precise regulation of NAD^+^ synthesis and compartmentalisation in different cellular contexts is not fully understood and thus prompted us to investigate NAD^+^ transporter, SLC25A51, when it emerged as one of the top hits. Recently, SLC25A51 was identified to be responsible for the import of the NAD^+^ co-factor into the mitochondria and shown to play critical roles in regulating mitochondrial NAD^+^ levels and NAD^+^ compartmentalisation during liver regeneration^87^, aortic disease development^88^, beta-cell senescence^89^ and in various cancer cells^37–39,48,90^. Mechanistically, SLC25A51 overexpression in cancer cells in part exacerbates tumour growth through the dysregulation of NAD^+^-dependent reactions^91^, enhancing PARP1-dependent DNA repair^92^ or promoting OXPHOS^37–39^. Similar to observations upon SLC25A51 depletion in cancer cells, we saw mitochondrial respiratory defects and reduced mitochondrial oxidation upon the loss of SLC25A51 in naïve ESCs. Depmap data indicate that *Slc25a51* shows significant viability effects in various cancer cell line screens, However, even cancer cells most strongly enriched for SLC25A51 dependencies do not absolutely require it^37–39^. In contrast to these studies, naïve ESCs suffer much stronger phenotypes upon SLC25A51 loss, where its expression appears strictly essential. It is known that naïve ESCs have higher TCA and oxidative activity in comparison to S/LIF ESCs^43,44,93,94^. S/LIF ESCs are less reliant on mitochondrial respiration and may therefore be less sensitive to the loss of SLC25A51. This is supported by our observation that SLC25A51 loss in naïve ESCs seems to bring mitochondrial respiratory rates down to that of S/LIF ESCs. *Slc25a51* KOs also have reduced glycolytic capacity and reduced glucose contribution to TCA intermediate anaplerosis. This would be particularly detrimental to naïve ESCs because glucose is the major carbon contributor to the TCA cycle whilst S/LIF ESCs depend more on glutamine^18^. The higher dependence on OXPHOS in naïve ESCs and inability to upregulate glycolysis, due to a decrease in cytosolic NAD^+^ abundance, likely explains SLC25A51 essentiality in naïve ESCs. More akin to cancer cells, self-renewal is in contrast not strictly SLC25A51-dependent in S/LIF ESCs and in the somatic cell line, NIH3T3. Interestingly however, analyses performed in cancer lines revealed that SLC25A51 is co-essential with several mitochondrial-localised SLCs including SLC25A32, SLC25A26, SLC25A19 and SLC31A1^39^, which are also top candidates identified in our screen. These data suggest a co-option of early development-specific SLCs to regulate metabolic programs that also drive or support cancer progression. It will be interesting in future studies to probe the requirement for these and other SLCs in human pluripotent cells.

As well as exploring the function of SLC-based metabolite compartmentalisation in ESCs, we also provide evidence to link this compartmentalisation to cell fate. Though literature is sparse, there are studies demonstrating that context-specific expression of SLCs can regulate the epigenome in various cancer cell lines^40,95^. To the best of our knowledge, this is one of the first reports in a stem cell context of the coupling of an intracellular SLC transport function to the maintenance of the cellular chromatin status. Specifically, we observed an increase in H3K27Ac that is typically already enriched on naïve ESC chromatin^55–58^. We speculate that this is due to the cellular depletion of NAD^+^ and, consequently, lower activity of NAD^+^-dependent histone deacetylases, SIRTs. We also noted an enrichment of H3K27me3, a mark typically associated with bivalent domains in ESCs^59^. These bivalent domains are typically lineage-associated genes that are marked by both repressive H3K27me3 and activating H3K4me3^67,69,70^. Indeed, *Slc25a51* KOs are unable to downregulate the naïve pluripotency circuit, and show defective activation of the EpiLC circuitry. A persistence of naïve pluripotency factor expression and reduced expression of EpiLC factors could be due to the enrichment of H3K27ac and H3K27me3 respectively, at those genomic loci. These results support the notion that the ESC chromatin is sensitive and adapts to metabolic fluxes, with SLC25A51 being one such key mediator.

The observation that SLC25A51 loss compromises differentiation at first glance appears paradoxical, since its loss is already incompatible with naïve ESC viability. We postulate that SLC25A51 can have roles in both maintaining ESC viability and promoting differentiation. We noticed from the CRISPR dropout screen that the β-score of SLC25A51 further decreased in EpiLCs (Fig. S1E). This was the first hint that SLC25A51 could not only be essential in naïve ESCs, but that its persistent expression could also be required for pluripotency exit. Additionally, proliferation experiments indicate that while *Slc25a51* KOs are not viable under long term culture in 2i/LIF, they can be maintained for around a week. Given the variability of lentiviral-based CRISPR/Cas9 editing, the exact contributions of heterozygous mutants to the phenotype across experiments is unknown. Notably, a recent study examining the requirement for SLC25A51 in liver regeneration in *Slc25a51-*heterozygous mice reported that no homozygous pups could be recovered^87^. It will be exciting in future to explore the role in SLC25A51 in further differentiation experiments and in embryo development. Uncovering why SLC25A51 appears to be a unique requirement in the context of development would further illuminate our understanding of the metabolic underpinnings of OXPHOS dependency and its link with cell fate.

## METHODS

### Cell culture

All cells were maintained at 37°C in a 5% CO2 humidified chamber. The medium was refreshed daily. Mouse E14Tg2A (E14; male) ESCs (Hooper et al., 1987) were cultured under feeder-free conditions unless otherwise stated. For S/LIF cultures, ESCs were plated on 0.2% gelatin coated plates in ES-FBS (DMEM GlutaMAX containing sodium pyruvate (Thermo Fisher Scientific), 15% HI-FBS (Gibco), 0.1 mM 2-Mercaptoethanol (Millipore), 0.1 mM non-essential amino acids (Gibco)), supplemented with 1,000 U/mL LIF (ESGRO, Millipore). Ground state naive 2i/LIF ESCs were derived by switching S/LIF medium to N2B27 medium (equal parts DMEM/F12 (Gibco) and Neurobasal (Gibco)), 1X B27 (Invitrogen), 1X N2 (Invitrogen), 0.1 mM 2-Mercaptoethanol and 2 mM L-glutamine (Sigma), supplemented with 1000 U/mL LIF, 1 μM PD0325901 (Stemcell Technologies) and 3 μM CHIR99021 (Cambridge Biosciences). The expanded colonies were passaged by dissociation with TrypLE (Gibco) and cultured for two weeks before experimental use and freezing as naïve ESC stocks. S/2iLIF (ES-FBS supplemented with 1000 U/mL LIF, 1 μM PD0325901 and 3 μM CHIR99021) cells were adapted from S/LIF ESCs for 2 weeks prior to experiments. Lenti-X 293Ts (Takara Bio) and NIH3T3s were maintained in DMEM Glutamax supplemented with 0.1mM non-essential amino acids, 10% Hi-FBS and 0.1 mM 2-Mercaptoethanol. Cells routinely tested negative for mycoplasma (Lookout Mycoplasma PCR Detection Kit).

### Generation of *Rosa26-Cas9* expressing mESC line

*Rosa26-CBh-Cas9* (GeneCopeia; #SH351) was linearised near one end of the *Rosa26* homology arm using XhoI (NEB) and cleaned via sodium acetate precipitation. The linearised *Rosa26-CBh-Cas9* and *px458-Rosa26-BFP* (Addgene plasmid # 64216) targeting vector were co-transfected into S/LIF ESCs using Lipofectamine 3000 at a molar ratio of 3 donor vector:1 targeting vector. Cells were allowed to recover for a day prior to selection of stably integrated Cas9 in the presence of 150 μg/mL Hygromycin B for 3 days, then individual colonies picked for analysis of Cas9 expression and genotyping, using primers available in Table S5. Western blotting was carried out to verify the expression of Cas9 protein in the clones. Verified clones were expanded, frozen down as stocks and adapted onto N2B27 2i/LIF media. A single clone, B9 (Cas9^+/-^) was used in this study. Cas9-expressing ESCs were maintained in media containing 150 μg/mL Hygromycin (Invitrogen).

### *Slc25a32* and *Slc25a51* KO clone generation

B9 Cas9-expressing ESCs were transduced in medium supplemented with 8 μg/mL of polybrene and lentivirus containing a plasmid encoding for sgNTC (non-targeting guide), sgSlc25a3*2* or sgSlc25a51. 2 days after infection, cells were selected with 1 μg/mL of puromycin. Single clones were generated following crude gDNA extraction and genotyping of cell lines. The same primers were used for PCR amplification and Sanger sequencing. INDEL analysis was carried out with DECODR^96^. Primer sequences are available in Table S5.

### Induction of EpiLCs

EpiLC induction was carried out with reference to ref^97^. Prior to EpiLC induction, naive ESCs were adapted on 16.7 μg/mL fibronectin (Sigma-Aldrich) for two days. EpiLCs were induced by plating cells at a density of 10,500 -12,500 cells cm^−2^ on a 6-well plate coated with 16.7 μg/mL fibronectin in differentiation medium (N2B27FGF/A) comprising N2B27 medium supplemented 20 ng/mL activin A (R&D Systems), 12 ng/mL bFGF (R&D Systems) and 1% Knockout-serum (Gibco). The medium was changed daily, and EpiLCs were harvested for analysis at timepoints indicated in figures. For sgRNA targeted ESCs, at 72h post-selection, cells were dissociated and reseeded onto 16.7 μg/mL fibronectin-coated dishes at 1:5 ratio. After fibronectin adaptation for 2 days, the cells were dissociated and reseeded into N2B27 FGF/A on fibronectin for differentiation into EpiLCs. The medium was changed daily, and EpiLCs were harvested for RT-qPCR and western blot after 48 h.

### CRISPR library amplification

A pooled lentiviral CRISPR mouse SLC (mSLC) knockout library, containing plasmids expressing *S.pyogenes* Cas9 (SpCas9) together with one of 2,384 *sgRNAs* targeting 378 SLCs (6 *sgRNAs* per gene) and 119 nontargeting *sgRNAs*, was utilised in this project (Mouse SLC Knockout Library was a gift from Giulio Superti-Furga (Addgene #141436). Each SLC gene is targeted by six *sgRNAs*. The *sgRNA* library amplification was optimised with reference to the manufacturer’s protocol. Briefly, Endura^TM^ electrocompetent cells (Lucigen) were thawed on ice for 15 min. In a chilled 1.0 mM cuvette, 25 μL of electrocompetent cells was transformed with 100 ng (50 ng μL−1 stock) of the library via high-efficiency electroporation with Gene Pulser^TM^ (BIO-RAD). Transformation efficiency was maintained at a minimum representation of 1000 colonies per gRNA. Subsequently, the colonies were scraped and purified using the HiSpeed Plasmid Maxi Kit (Qiagen). Amplification of purified library was carried out according to the manufacturer’s protocol with the following setup: 1X PfuUltra II Hotstart polymerase (Agilent), 20 ng plasmid library per 1 μg gDNA, 0.5 μM forward primer and 0.5 μM reverse primer. Faithful amplification of the library was confirmed by of both the original and amplified mouse SLC knockout libraries. Guide representation and coverage analyses were carried out using the python script provided by Joung and colleagues^98^.

### SLC KO CRISPR lentivirus library generation

The day before transfection, Lenti-X 293Ts were seeded on 0.1% (w/v) Poly-L-lysine coated (Sigma) dishes at a density of 138,000 cells cm^2^ and allowed to adhere overnight. CRISPR library plasmids or positive control plasmids were transfected using Lipofectamine 3000 (Thermo Fisher) with the ratio of packaging plasmid psPAX2 (Addgene Plasmid #12260), envelope plasmid pMD2.G (Addgene Plasmid #12259) and transfer plasmids being 1.5:1:2. 6 h post-transfection, plates were refreshed with lentivirus packaging media (high glucose DMEM Glutamax, 5% HI-FBS, 1X MEM non-essential amino acids and 0.1 mM 2-Mercaptoethanol). 48 h post-transfection, culture media was centrifuged to remove debris, filtered through 0.45 μM filter and stored at 4°C. Plates were refreshed and 24 h later, the media was again harvested as above. Lentiviruses collected on 48 h and 72 h timepoints were concentrated using the Amicon ultracentrifugal units (100 kDa), spun at 1500 xg, maintained at 4°C. Concentrated lentiviruses were aliquoted and snap frozen. Once thawed, unused portions of the aliquots were discarded. Determination of lentivirus titres were performed in 96-well plates. It is important to note that the titre of each lentivirus batch was separately determined for each cell type. ESCs were infected in suspension with various dilutions of the lentivirus, in the presence of 8 μg/mL Polybrene (Tocris). Cells were allowed to recover in media devoid of polybrene for a day, before three days of selection of infected cells with 1.2 μg mL^−1^ of Puromycin (Stratech scientific). When the wells of uninfected cells have died off in the presence of puromycin, cell viability was determined using CellTiter-Glo 2.0 (Promega). The formula for titer calculation is as follows: Titer (TU/ mL) = Number of cells × [Slope] × 1000 μL, where, Number of cells refers to the number of cells added on the day of lentivirus infection; Slope refers to the gradient of best-fit line plotted based on a series of infections at various dilutions; and transforming units (TU) is the unit of measure for the titer.

### SLC CRISPR KO screen

ESCs were infected in duplicates with lentivirus containing mSLC KO library at a low multiplicity of infection (MOI) of 0.3 to ensure high probability of single sgRNA integration per cell. The cultures were allowed to recover for 48 h before selection for 7 days with 1.2 μg/ml puromycin. Genomic DNA (gDNA) was harvested after 7 days of selection. During selection, cells were split and reseeded to maintain 1000x coverage to ensure that guides were not lost by random chance. Selected cells were then adapted on 16.7 μg ml^−1^ fibronectin-coated dishes for 2 days, gDNA was harvested. The cells were differentiated into EpiLCs for 48 and 72 h, with gDNA being harvested at both time points. At each time of the time point stated, 3 × 10^6^ cells were harvested for amplification. gDNA was extracted using the GenElute^TM^ Blood Genomic DNA Kit (Sigma-Aldrich) according to the manufacture’s protocol. Owing to the low library complexity of gRNA libraries, which have the tendency to produce low quality sequencing data, ten forward staggered primers, each containing one to ten additional nucleotides after the Illumina read 1 sequencing primer were designed to generate offset reads, together with a unique, barcode-containing reverse primer for each sample to demultiplex the reads in the pooled sequencing run. For each library, the number of reactions were scaled up such that all the gDNA harvested from the screen was amplified. The setup was as follows: 1X PfuUltra II Hotstart polymerase (Agilent), 20 ng plasmid library per 1 μg gDNA, 0.5 μM forward primer and 0.5 μM reverse primer. The PCR reaction was run according to the manufacturer’s protocol. Primer sequences are listed in Table S5. The PCR reactions were pooled and purified with Sample Purification Beads (NEBNext) using double size selection to remove the template and primer dimers. Libraries were quantified, diluted in Nextseq diluent (RSB + Tween-20) and pooled in equimolar quantities (5 nM) for multiplex sequencing on the Illumina NextSeq2000 platform to generate single-end 80 bp reads (with single 8 bp index and 5% PhiX spike-in control).

### CRISPR screen analysis

Pooled samples were first processed using RTA (version 3.9.25) with default filter and quality settings. The reads were demultiplexed with bcl2fastq 2_2.20.0 (allowing zero mismatches). Initial analysis of guide representation and coverage was carried out using the python script provided by Joung and colleagues^98^. Prior to downstream analysis, hard trimming to remove 5’ ends with variable lengths was first carried out with cutadapt. Starting from the trimmed FASTQ files, the screen analysis was performed with MAGeCK 0.5.9.2^99^ and R 4.3. Essential genes were then called under the maximum likelihood estimation (MAGeCK-MLE) method and p-values were adjusted for multiple testing using the Benjamini-Hochberg method (FDR). Genes were ranked based on β-scores. To identify ESC essential genes, representation of the genes was compared against that of the screen library. EpiLC candidates were identified by comparing guide representation of the genes in ESCs vs 72h EpiLC conditions. CRISPR screen data are supplied in Table S1.

### Cloning of lentiviral CRISPR plasmid targeting single genomic locus

Individual guides targeting the top 20 CRISPR screen hits were cloned into the lentiGuide-Puro (Addgene Plasmid #52963) backbone for downstream validation^100^. 3 guides targeting each gene were cloned alongside 2 non-targeting control guides (sequences available in Table S5). 5 μg of LentiGuide-puro was digested and dephosphorylated with FastDigest BsmBI (Fermentas) and FASTAP (Fermentas) for 30 min at 37°C. The digested plasmid was then gel purified using the QIAquick Gel Extraction Kit. Pairs of guide oligos were phosphorylated and annealed by incubation with T4 PNK. Annealed oligos were diluted 1:200 and ligated with BsmBI-digested vector backbone, catalysed by Quick Ligase (NEB). Recombinant plasmids were transformed into Stbl3 competent cells (Thermo Fisher). Colonies were picked, amplified and sequenced to ensure proper integration and no mutation in guide sequences. Plasmids were packaged into lentiviruses, following the procedure outlined in lentivirus generation, and stored in aliquots as unconcentrated lentivirus.

### Colony formation assay and alkaline phosphatase staining

A day prior to transduction, 2.0 × 10^4^ cells were seeded per well in a 12-well plate. Cells were transduced with 20 μL of unconcentrated lentivirus and 8 μg/mL of polybrene. After recovering for a day, cells were subjected to 1 μg/mL puromycin selection. Following five days of selection, cells were fixed with 4% paraformaldehyde (Thermo Scientific), and stained for alkaline phosphatase (Vector Laboratories) according to manufacturer’s instructions. Plates were air dried and imaged using the EVOS M700 microscope at 10X magnification. Images were processed in CellProfiler (Version 4.2.6).

### CellTiter-glo assay

Lentiviruses targeting the same genomic locus were pooled in equimolar ratios for transductions. One day prior to transduction, 1000 cells were seeded per well in a 96-well plate. Cells were transduced with 6 μL of unconcentrated lentivirus in medium supplemented with 8 μg/mL of polybrene (Tocris). NIH3T3 cells were co-transduced with the sgRNA plasmid and lentiCas9-Blasticidin (Addgene Plasmid # 52962). After recovering for a day, cells were subjected to 1 μg/mL puromycin selection and cell viability was determined at 24, 48, 72, 96/120 h post-selection. An equal volume of CellTiter-Glo 2.0 (Promega) reagent was added to lyse the cells. Luminescence value was recorded on the Omega plate reader as a readout of ATP quantity, which is proportional to the number of live cells in the well. To quantify ATP levels, cell number normalised samples were treated with an equivalent volume of CellTiter-Glo 2.0 reagent.

### Reverse transcription quantitative PCR (RT-qPCR)

Cells were washed, dissociated and total RNA was extracted and purified with RLT lysis buffer (Qiagen) containing 1:100 beta-mercaptoethanol. Total RNA was purified and treated with DNase I according to manufacturer’s protocol using RNeasy mini kits (Qiagen) and eluted in 30 μL of RNase-free water. The amount and quality of RNA were determined using Nanodrop One (Thermo Fisher Scientific). Up to 1 μg of total RNA was used as input for complementary DNA (cDNA) synthesis, using the High-Capacity RNA-to-cDNA kit (Applied Biosystems). Quantitative PCR (qPCR) was conducted using SYBR green (KAPA, Rox Low) on the QuantStudio^TM^5 Real-Time PCR System (Thermo Fisher Scientific). All gene expression data was normalised to two housekeeping genes: *Rpl7* and *H2A*. Relative gene expression levels were calculated using the ΔΔCt method. Primers used for qPCR are listed in Table S5.

### Western blotting

Whole cells extracts were lysed in ice-cold RIPA buffer (50 mM Tris pH 8, 1 mM EGTA, 1% Triton CX-100, 0.1% deoxycholate de sodium, 140 mM NaCl) completed with 1:100 Halt protease inhibitor (Thermo Fisher Scientific) and 2 mM DL-Dithiothreitol (Sigma Aldrich). Lysates were incubated on ice for 15 min, subjected to sonication at high setting for 10 cycles of 30 s ON and 30 s OFF (Diagenode Biorupter® Plus) and followed by another 30 min incubation at 4°C and cell debris was pellet at 15,000g for 15 min. Proteins were quantified with BCA assay (Pierce), and equal amounts were fractionated on a 4-12% Bolt Bis-Tris plus SDS-PAGE (Thermo Fisher Scientific). Subsequently, the protein bands were transferred onto a PVDF membrane using the iBlot2 Dry blotting system (Thermo Fisher Scientific) at 15 V for 7 mins (5 min 30 s for histones). Blocking was done in 5% Milk (dissolved in 1X PBS and 0.2% Tween-20 (PBST)) at RT for 1 h and incubated with primary antibodies O/N at 4°C. The following day, the membrane was washed thrice with PBST and incubated with the appropriate HRP-conjugated secondary antibodies at RT for 1 h. After 3 washes with PBST, the PVDF membrane is detected by Clarity^TM^ western ECL substrate on the Amersham Imager 800. The antibodies used and their respective dilutions are listed in Table S5. Uncropped blots are provided in Fig. S11.

### Mitochondria staining

Cells were washed, trypsinised and resuspended in 1X PBS containing either 20 nM TMRM (Thermo Fisher Scientific) or 100 nM Mitotracker Green FM (Cell Signaling Technology). TMRM positive control cells were treated with 50 μM CCCP for 30 min at 37◦C, 5% CO2, washed once in 1X PBS before proceeding with TMRM staining. Following that, cells were processed for flow cytometry. The cell suspension was incubated with the stains at 37◦C, 5% CO_2_ for 1 h. The cells were then pelleted, resuspended in 1X PBS containing 1:8000 Sytox Blue and filtered through a cell-strainer to ensure dissociation into single cells. Cells were then analysed on the BD LSR II analyser with the following lasers: 450_50 V-A, 525_50 V-A and 610_20 V-A. At least 10,000 cells per condition were analysed, and unstained cells were also prepared for gating purposes. Data was visualised and quantified on FlowJo.

For live cell imaging, the cells were directly seeded onto matrigel-coated μ-Slide 8 Well slides (ibidi), in 1X PBS containing 0.005 mg/mL Hoechst 33342 and TMRM/Mitotracker Green FM, then incubated at 37◦C, 5% CO_2_ for 1 h. The cells were then washed twice in 1X PBS and immediately imaged on the Leica SP8, at 40X under oil immersion. The following laser excitations were used: 408 nm for Hoechst 33342, 488 nm for Mitotracker green FM and 574 nm for TMRM. At least 100 cells per condition were imaged. Gating strategy is shown in Fig. S12.

### Immunofluorescence

Cells were imaged as single cells or fixed in situ as colonies. For imaging as single cells, 8-chamber polystyrene vessel were pre-coated with 1:500 Matrigel at 37°C for at least 30 min. 1-1.5 × 10^5^ cells were plated into each chamber and incubated at 37°C, with 5% CO_2_ for 30 min -1 h. Cells are then washed for with 1X PBS, on a rocker for 3 min, then fixed with 4% Paraformaldehyde diluted in PBS for 10 min at RT. Cells that were fixed in situ were grown on 0.2% gelatin-coated coverslips for 2 days before fixation with 4% PFA, supplemented with 0.1% Triton X-100, for 10 min. Fixed cells were then washed twice in 1X PBS, rocking for 3 min during each wash. Cells were blocked in 0.2% Triton-X100 in 1X PBS for 10 min and washed twice in 1X PBS. This was followed by blocking in 3% BSA in 1X PBS. The blocking buffer was then replaced with primary antibodies (diluted in blocking buffer, Table S5) targeting proteins of interest and incubated overnight at 4°C. The following day, the chambers were washed 3 times with 1X PBS, with 3 min rocking during each wash. 1:500 secondary antibodies, also diluted in blocking buffer, were then added to the chambers and incubated in the dark at RT for 1 h. The chambers were then washed twice with 1X PBS, with 3 min rocking during each wash. To counterstain the nuclei, 0.1 μg/mL of DAPI (Thermo Scientific) was then added and incubated at RT for 30 min. The chambers were again washed twice in 1X PBS, with 3 min rocking during each wash. Right before imaging, the slides were mounted with Vectashield Antifade mounting medium (without DAPI) (Vector Laboratories) and sealed with nail varnish. Immunofluorescence images were captured on an Leica SP8, with 40X or 63x lens under oil immersion. Images were analysed on either Fiji or Cell profiler.

### Seahorse flux assays

Seahorse XFp cell mito stress test (Agilent Technologies) and glycolytic stress test kits (Agilent Technologies) were used to measure oxygen consumption (OCR) and glycolytic flux (ECAR) respectively. OCR and ECAR were measured according to the manufacture’s protocol. One day prior to analysis, the XFe96/XF Pro sensor cartridge was hydrated in Seahorse XF calibrant and degassed overnight at 37◦C in a non-CO_2_ incubator. On the day of experiment, 3.5 × 10^4^ cells were seeded directly onto 0.2% gelatin-coated Seahorse XFe96/XF Pro Cell Culture Microplates (Agilent Technologies). For in situ assays, 15,000 to 30,000 cells were seeded on 0.2% gelatin coated seahorse microplates 2 days prior to the seahorse assay. The plate was equilibrated at RT for 30 min and transferred to a 37°C incubator for another 1.5 h to allow cells to adhere to the plate. Following incubation, the wells were washed, and the medium was replaced with Seahorse XF media supplemented with 2 mM glutamine (Agilent Technologies). For mitochondria stress test, XF DMEM was supplemented with 10 mM glucose, 1 mM pyruvate and 2 mM L-glutamine. For the glycolytic stress test, XF DMEM was supplemented with 2 mM L-glutamine only. Plates were incubated in a non-CO_2_ incubator at 37◦C for 1 h to degas. The mitochondrial stress test was carried out with injections of 1.5 μM oligomycin, 1 μM FCCP, 0.5 μM rotenone/antimycin A and 2.5 μM of Hoechst33342. The glycolytic flux assay was performed in both basal conditions and after injection of 10 mM glucose, 1.0 μM oligomycin, 50 mM 2-DG and and 2.5 μM of Hoechst33342. For the in situ assays, following the seahorse experiment, the plates were incubated in 37°C for another 10 min to ensure even Hoechst33342 staining and fluorescence intensity (as a read out of relative cell number) were measured using the Clairostar plate reader (top optics with matrix scan 15 × 15, Ex355-20 and Em455-20).

### Nascent transcription and translation assays

ESCs were seeded per chamber in matrigel-coated chambered cell culture slides (Falcon) and allowed to attach for 30 min. For nascent transcription, ESCs were cultured for 1 h in ESC media supplemented with 1 mM EU. For nascent translation, methionine depletion were first carried out for an hour in methionine-free medium prior to the addition of 50 μM HPG and incubating for another hour at 37◦C. Following incubations, cells were fixed in 4% PFA for 15 min and permeabilised in 0.5% Triton X-100 for 20 min. Nascent RNA and proteins were labelled using the Click-iT^TM^ RNA and HPG Alexa Fluor 594 Imaging Kits (Thermo Fisher Scientific) respectively. Cells were then stained with DAPI (Thermo Scientific) for 15 min. Immediately before imaging, slides were mounted in VectaShield Antifade (no DAPI) (Vector Laboratories) and sealed with nail varnish. Confocal images were taken on a Leica SP8 fluorescent microscope under an oil immersion 40× objective.

### Mitochondria isolation

Mitochondria were isolated from ESCs using the Mitochondria isolation kit for mouse tissue (Miltenyi Biotec) according to manufacturer’s protocol. Briefly, cells were washed, typsinised, and again washed twice in ice-cold PBS. On ice, 1 mL pre-chilled lysis buffer, completed with 1X HALT protease inhibitors, was added to the cell pellets. Lysis was allowed to proceed on ice for 15 min. The suspension was topped up to 10 mL with 1X separation buffer. 50 μL of Anti-TOMM22 microbeads was added to magnetically label the mitochondria, incubated at 4°C on a rotator. With the LS column placed on the QuadroMACS Separation unit, the cell homogenate was filtered through a pre-separation filter and the LS column. The LS column was rinsed 3 times prior to elution. The same number of cells were used for all conditions.

### Lysate based NAD/NADH quantification

For measurement of mitochondria NAD/NADH content, isolated mitochondria were centrifuged at 13,000g at 4°C for 2 min. Mitochondria pellet were resuspended in PBS and plated for NAD/NADH-glo^TM^ assay. Mitochondria were extracted in lysis buffer (1% (v/v), 0.2N NaOH) and split equally into two separate wells. To one well, 25 uL of 0.4 N HCl was added to deplete NADH. The samples were incubated at 60◦C for 15 min. The samples were then allowed to equilibrate at room temperature for 10 min, followed by the addition of 25 uL of 0.5 M Trizma base to HCl-treated wells. To the remaining wells, 50 uL of HCl/Trizma was added to deplete NAD^+^ species. An equal volume of NAD/NADH-Glo detection reagent was added to each sample and resuspended well. The plate was incubated at RT for 60 min, followed by luminescence quantification on the Omega plate reader with a UV lens filter at 562 nm excitation. For whole cell NAD/NADH detection, the same procedure was applied, starting from cell number normalised pellets.

### Stable isotope tracing and metabolite extraction for gas chromatography–mass spectrometry (GC-MS)

The GC-MS method was adapted from ref ^101^. Briefly, 100 – 200,000 cells were seeded in 6-well dishes. The next day, cells were transduced with lentivirus containing sgNTC, sgSlc25a32 or sgSlc25a51, according to the protocol described above. This was followed by 120h of antibiotic selection to eliminate unedited cells. For isotope tracing experiments, DMEM without glutamine and/or glucose were used, and cells were labelled for 6 h, a timepoint determined by a time course steady state labelling experiment. On the day of isotope tracing, medium was replaced at t=-1h and at t=0 the medium was changed again to medium depleted of glucose or glutamine, supplemented with either [U-^13^C]glucose (Cambridge Isotope Laboratories) or [U-^13^C]glutamine (Sigma-Aldrich), to the same final concentration as in conventional culture medium. For each condition, four to six technical-replicate wells were used. An additional two replicate wells were seeded and treated alongside the experimental wells for cell counting. The cell numbers were used to normalize metabolite measurements during downstream analysis. 6 h post-labelling, the culture medium was decanted, and the cells were washed twice with ice-cold PBS. The culture plate was immediately placed onto a bed of dry ice and 362.5 μL of ice-cold methanol was added to quench the wells. The wells were then scraped, and the suspension collected into a pre-chilled 1.5 mL Eppendorf tube containing 90 μL of water, 80μL of chloroform and 1 nmol scyllo-inositol internal standard (Scientific Laboratory Supplies). The wells were rescraped with an additional 362.5 µl of cold methanol, and this was added to the same corresponding microcentrifuge tube. The mixture was vortexed thoroughly, sonicated in the cold room with three cycles of 8 min ON and 8 min OFF and incubated at 4°C overnight for metabolite extraction. The following day, the samples were spun down at 15,000 rpm for 5 min at RT to remove precipitated debris. The supernatants were then transferred to fresh Eppendorf tubes and dried in the Savant SpeedVac SPD2030 Vacuum Concentrator (Thermo Fisher Scientific). All the reagents used for metabolite extraction are LC-MS grade. The dried samples were kept on ice and resuspended in a 3:3:1 (vol/vol/vol) Methanol/Water/Chloroform (350 µl total), to separate polar metabolites into an upper aqueous phase and apolar metabolites in the lower organic phase. The mixture was vortexed and spun down at 15,000 rpm for 5 min at 4°C.

### Gas chromatography-mass spectrometry (GC-MS)

150 µL of the aqueous layer was transferred into a scintillation vial (Agilent) containing a vial insert and dried in the SpeedVac. To each sample, 40 µL methanol was added and dried in the SpeecVac. This step was repeated twice. To each dried sample, 20 μL of 20 mg/mL methoxyamine (dissolved in pyridine) was added, vortexed briefly and left to stand at RT overnight, for derivatisation. The next day, metabolites were derivatised by adding 20 µL N,O-bis(trimetylsilyl)trifluoroacetamide + 1% trimethylchlorosilane (Sigma). The samples were vortexed briefly and incubated at RT for 1h. Metabolite analysis was performed by GC-MS with the Agilent 8890/5977B GC-MS instrument fitted with a Gerstel MPS Autosampler. The gas chromatograph was operated in spitless injection mode (injection temperature of 270°C), with constant helium flow in electron-impact ionisation mode, onto 30 m + 10 m × 0.25mm DB-5MS + DG column. The initial temperature was held at 70°C for 2 min, then increased to 295°C at the rate of 12.5°C/min, then to 320°C (held for 3 min) at 25°C/min. Data analysis was performed using in-house software MANIC (v. 3.0.20), based on the software package GAVIN^102^. All the peaks identified in each sample were manually inspected and verified against the known spectra and retention times for each metabolite. Normalisation was carried out with respect to the internal standard peak area and cell number. Natural abundance of carbon isotopes was also corrected for within the MANIC software. Fractional labelling of individual metabolites was calculated as the fraction of carbons in the metabolite pool that were ^13^C atoms after correction for natural abundance. Processed GC-MS data are available in Table S2.

### Metabolite extraction by liquid chromatography-mass spectrometry (LC-MS)

The following extraction protocol was adapted from ref^103^. Extraction solvents were prepared fresh and kept on ice. 1X PBS was prewarmed to 37°C. All experiments were carried out in 6-well plates; parallel wells were seeded and counted to normalise extraction to cell numbers and an empty well to account for background signal was included. Cells were seeded to ensure that there were between 1.0-2.0 × 10^6^ cells per well at the time of extraction. At experimental endpoints, medium was quickly aspirated and wells were washed twice in warm 1X PBS. To each well, 500 μL (per 1.0 × 10^6^ cells) of extraction solvent (40:40:20 Acetonitrile/Methanol/Water) and quenched a -20°C freezer for 45 min. With the plates on ice, the wells were then thoroughly scrapped and extracts collected in a protein lo-bind tube. An equivalent volume of a mixture of 80:10:10 Water/Methanol/Acetonitrile was then added to each well, scraped and collected in the same lo-bind tube. Samples were vortexed for 30 s and centrifuged at 17,000 xg at 4°C for 10 min to ensure the complete precipitation of proteins. The supernatants were transferred to fresh DNA lo-bind tubes and 17,000 xg at 4°C for 10 min to ensure that the protein precipitates were completely cleared. Eluates corresponding to 1.0 × 10^6^ cells were collected in fresh DNA lo-bind tubes and dried in the Savant SpeedVac SPD2030 Vacuum Concentrator with no temperature setting. Dried pellets were then stored at -80◦C if not directly processed for LC-MS. At the time of LC-MS run, cell extracts equivalent to material from 1.0 × 10^6^ cells were thoroughly resuspended in 50 μL of 50% Acetonitrile. A pooled quality control sample was made by mixing equivalent volumes of all samples and injected several times across the run to monitor analytical reproducibility.

### Acid metabolite extraction for NADP/NADPH quantification by liquid chromatography-mass spectrometry (LC-MS)

The following extraction protocol was adapted from ref^104^. Extraction solvents were prepared fresh and kept on ice. 1X PBS was prewarmed to 37°C. All experiments were carried out in 6-well plates; parallel wells were seeded and counted to normalise extraction to cell numbers and an empty well to account for background signal was included. Cells were seeded to ensure that there were between 1.0-2.0 × 10^6^ cells per well at the time of extraction. At experimental endpoints, medium was quickly aspirated and wells were washed twice in warm 1X PBS. To each well, 500 μL (per 1.0 × 10^6^ cells) of extraction solvent (40:40:20 Acetonitrile/Methanol/Water + 0.5% formic acid) and quenched a -20°C freezer for 3 min. The formic acid was then neutralised with 43 μL of 15% (w/v) ammonium bicarbonate per million cells. With the plates on ice, the wells were then thoroughly scrapped and extracts collected in a protein lo-bind tube. An equivalent volume of a mixture of 80:10:10 Water/Methanol/Acetonitrile was then added to each well, scraped and collected in the same lo-bind tube. Samples were vortexed for 30 s and centrifuged at 17,000 xg at 4°C for 10 min to ensure the complete precipitation of proteins. The supernatants were transferred to fresh DNA lo-bind tubes and 17,000 xg at 4°C for 10 min to ensure that the protein precipitates were completely cleared. Eluates corresponding to 1.0 × 10^6^ cells were collected in fresh DNA lo-bind tubes and dried in the Savant SpeedVac SPD2030 Vacuum Concentrator with no temperature setting. Dried pellets were then stored at -80°C if not directly processed for LC-MS. At the time of LC-MS run, cell extracts equivalent to material from 1.0 × 10^6^ cells were thoroughly resuspended in 50 μL of 50% Acetonitrile and 10 mM Ammonium bicarbonate. A pooled quality control sample was made by mixing equivalent volumes of all samples and injected several times across the run to monitor analytical reproducibility.

### LC-MS

For both acid and water extracted samples, liquid chromatographic analyses were performed on a Vanquish Flex Binary UHPLC system (Thermo Scientific) coupled to a benchtop hybrid quadrupole-Orbitrap Q Exactive mass spectrometer (Thermo Scientific). Metabolites in cell extracts were separated using the InfinityLab Poroshell 120 HILIC-Z (HILIC-Z), 2.1 × 100 mm, 2.7 m (PEEK lined) (Agilent Technologies) column with 100% Acetonitrile and 100% water + 20 mM ammonium acetate solution as mobile phases A and B respectively. The flow rate was set to 0.4 mL/min at 90% A (0-2 min), followed by a linear gradient from 90% finishing at 40% B (2-9 min), then back to 90% A (9.0-9.5 min) and held (time 9.5-14 min) to allow system re-equilibration. Sample injection volume was set to 2 μL (equivalent to material from 4.0 × 10^4^ cells). Ionization was performed in the positive mode using a heated electrospray ionisation source, with the following parameters: spray voltage 3.0 KV, heater temperature 450°C, capillary temperature 380°C, S-lens RF level 50, sheath and auxiliary gas flow rate, 60 and 20 units, respectively. Mass spectrometric data were acquired at high resolution (70,000 at m/z 200) in profile mode using an alternating Full MS scan (m/z 70 to 1100) and selected ion monitoring (SIM) (m/z 380-410, 807-820) methods. Automatic gain control (AGC) was set to 3e6 and maximum injection time 100 ms for full MS Scan and 380-410 m/z SIM, and 1e6 and 50 ms for the 807-820 m/z SIM. Standards were injected at 12 levels between 0.002 pmol and 200 pmol to construct a curve for quantification. Accurate quantification was achieved using isotopically labelled ^13^C_5_,^15^N-Methionine, ^13^C_5_-SAM, SAH-d4, AcetylcoA-d3 as internal standards. Data processing and quantification was performed on extracted ion chromatograms for targets using Skyline (MacCoss Lab software). NADP/NADPH quantification is semi-quantitative because metabolite concentrations were estimated from external calibration without an internal standard. Processed LC-MS data are available in Table S3.

### Histone extraction, propionylation and digestion

Histone extraction of the cells was performed using the HLB extraction protocol^105^ starting from an equivalent of 1 × 10^6^ cells per sample. Isolation of the nuclei was performed by resuspension in 200 µl hypotonic lysis buffer (10 mM Tris-HCl pH 8.0, 1 mM KCl, 1.5 mM MgCl_2_, 1 mM dithiothreitol (DTT), 1 mM PMSF, Halt Protease and Phosphatase Inhibitor Cocktail 100x (78440) and phosphatase inhibitor cocktails II and III (P5726 and P0044, Sigma-Aldrich). To promote lysis, samples were incubated at 4°C under rotation for 30 min and centrifuged at 10,000g to pellet the nuclei. Nuclei pellet was then resuspended in 0.4N HCl and incubated at 4°C under rotation for 30 min to ensure complete lysis of the nucleus. Consequently, the samples were centrifuged for 10 min at 16,000 xg. The pelleted fraction after HCl addition, containing the proteome, was preserved for subsequent sample preparation. The supernatant was then collected and trichloroacetic acid was added to a final concentration of 33% to precipitate the histones. The samples were incubated on ice for 30 min, followed by centrifugation at 16,000 xg for 10 min at 4°C to pellet the histones. After removal of the supernatant, the pellets were washed twice with ice cold acetone, each time followed by a centrifugation step of 7 min at 16,000 xg at 4°C and afterwards dried at RT. Of the resulting histone extracts, a fraction corresponding to 2 × 10^5^ cells of all replicate samples was isolated for histone quantification and normalization using an SDS-PAGE on a 6-18% TGX gel (Bio-Rad)^106^. Propionylation and digestion was performed on the remaining 8 × 10^5^ cells of each sample following an established protocol^107^.

### Proteome sample preparation

Pelleted proteins, obtained after HCl addition during histone extraction, were digested according to the S-Trap protocol (ProtiFi). Lysis buffer (5% SDS, 50 mM triethylammonium bicarbonate (TEAB)) was added to the protein pellet in a 1:1 ratio. The proteins were solubilized by sonication and vortexing. Following steps in the protocol were performed using an Andrew+TM automated liquid handling system (Waters Corporation, Milford, MA, USA). Reduction was achieved by adding DTT to a final concentration of 5 mM, followed by incubation at 37°C for 30 min at 500 rpm in a ThermoMixer Comfort (Eppendorf). Alkylation was performed by adding iodoacetamide to a final concentration of 15 mM and subsequently, samples were incubated in the dark at room temperature for 30 min at 500 rpm. 10% trifluoroacetic acid was added to acidify the proteins. Then, binding/wash buffer (100 mM TEAB in 90% methanol) was introduced, resulting in a fine protein suspension. The suspension was loaded onto S-Trap columns (ProtiFi) and vacuum was applied to trap the proteins in the depth filtration plugs. The trapped proteins were washed three times with binding/wash buffer with application of vacuum following each washing step. Proteins were digested directly on the S-Trap columns by adding a digestion buffer containing 1 μg trypsin/lys-C per sample. Digestion was performed through incubation at 47°C for 2 hours. Peptides were eluted sequentially with three elution buffers; 50 mM ammonium bicarbonate buffer (ABC), 0.1% formic acid (FA), and 50% acetonitrile (ACN) in combination with 0.1% FA in Milli-Q water, applying vacuum for 1 minute between each step. The eluted peptides were dried using an SPD111V SpeedVac concentrator (Thermo Scientific) at 40°C, and the dry samples were stored at -20°C until further analysis.

### Liquid chromatography and mass spectrometry analysis

Histone and proteome samples were resuspended in a mixture of 3% ACN in 0.1% FA and injection volumes were adjusted resulting in 800 ng of histones and 400 ng of peptides on column, respectively. Quality control (QC) samples were generated by mixing 2 μL of each sample, with a separate QC sample for histone and proteome analysis. Trapping and separation of the peptides was performed on a Triart C18 column (5 mm × 0.5 mm; YMC) and a Phenomenex Luna Omega Polar C18 column at 45°C (150 mm × 0.3 mm, particle size 3 μm), respectively, using a low pH reverse-phase gradient. Buffers A and B of the mobile phase consisted of 0.1% FA in water and 0.1% FA in ACN. A non-linear gradient of 20 minutes was used going from 3% to 45% Buffer B, followed by a washing step at 90% mobile phase B and an equilibration step at 3% mobile phase B (starting conditions). Histone and proteome samples were analyzed in separate randomized batches, with each batch including its own QC injection every five samples. Data acquisition was carried out on a ZenoTOF 7600 system (AB Sciex) operating in positive mode coupled to an ACQUITY UPLC M-Class System (Waters) operating in capillary flow mode (5 μl min-1).

Data-dependent acquisition (DDA) mode was used to analyze histone samples. Each cycle consisted of a full MS1 scan (m/z 350–1,250) with a duration of 100 ms, followed by an MS2 scan (m/z 140–1,800, high-sensitivity mode) with a duration of 12 ms. A maximum of 30 precursors (charge state +2 to +6) exceeding 300 c.p.s. were monitored, followed by an exclusion for 3 s per cycle. A collision energy of 12 V and a cycle time of 800 ms was applied. Ion source parameters were set to 4.5 kV for the ion spray voltage, 35 psi for the curtain gas, 20 psi for nebulizer gas (ion source gas 1), 60 psi for heater gas (ion source gas 2) and 200 °C as source temperature.

For proteome analysis, samples were analysed using data-independent acquisition (DIA) mode with a Zeno SWATH acquisition scheme. The setup included 85 windows spanning a precursor ion mass range of 399.5–903.5 Da, employing dynamic collision energy with CID as the fragmentation mode and an accumulation time of 11 ms. Ion source gas 1 and 2 were set to 15 and 60 psi respectively and curtain gas was set to 35 psi. MS1 covered a mass range of 400 – 900 Da with an accumulation time of 0.1 s and had a collision energy of 10 V. MS2 covered a mass range of 140 – 1800 Da.

### Histone PTM data analysis

Raw data from all runs were imported all runs were aligned in a single experiment in Progenesis QIP 4.2 (Nonlinear Dynamics, Waters) for feature detection. The 20 MS/MS spectra closest to the elution apex were selected for each precursor ion and merged into a single ∗.mgf file to search in Mascot (Matrix Science). Mascot is a database search engine that uses a probabilistic scoring algorithm to define peptide-to-spectrum matches (PSM). To identify the proteins present in the sample and to detect unexpected hPTMs, an error-tolerant search without biological modifications was performed against a complete reviewed and canonical mouse database (downloaded from UniProt on April 13, 2025) and supplemented with a stem cell culture contaminant library^108^. Next, the three MS/MS spectra nearest to the elution apex per feature were merged into a single MGF file and exported for a Mascot search including the following parameters: (1) a mass error tolerance of 20 ppm and 50 ppm for the precursor and fragment ions, respectively; (2) Arg-C enzyme specificity, allowing for up to one missed cleavage site; (3) variable modifications included acetylation, butyrylation, dimethylation, formylation, methylation and trimethylation on lysine, deamidation on asparagine and glutamine, oxidation of methionine and phosphorylation of serine and threonine; and (4) fixed modifications included N-terminal propionylation and propionylation on lysine. This Mascot result file (*xml-format) was imported into Progenesis QIP 4.2 for annotation. Features that were annotated as histone peptidoforms were manually validated to resolve isobaric near-coelution. To account for constant histone protein abundance, runs were normalized against all histone peptides, allowing quantification of changes in hPTMs rather than variations in histone expression. Outlier detection and removal was done based on the principal component analysis. Finally, the deconvoluted peptide ion data of all histones were exported from Progenesis QIP 4.2 for PTM summarization using MSqRob2PTM94. Processed data is available in Table S4.

### Proteome data analysis

Analysis of proteomics DIA data was performed using DIA-NN^109^ (version 2.1.0). Raw files were imported into DIA-NN, and preprocessing steps comprised noise reduction and peak picking. A spectral library was generated from a FASTA file containing mouse protein sequences retrieved from Uniprot (accessed on April 13, 2025), supplemented with contaminants. Peptide identification was performed using a combination of library matching and deep neural network prediction using double-pass mode as neural network classifier. The following analysis parameters were selected: peptide lengths were specified to range from 6 to 30 amino acid residues, while the precursor m/z values were limited to 400-1200 m/z (precursor charge: 1-4+). Trypsin was selected as the digestive enzyme, allowing for maximum one missed cleavage. Fixed modification for cysteine carbamidomethylation was applied, and methionine oxidation and N-terminal acetylation were designated as variable modifications. Quantification was performed using the robust LC high accuracy setting. Finally, peptide abundance tables were generated and exported for protein-level statistical inference using MS-DAP^110^. For visualization of results, BigOmics^111^ was used.

### Transmission Electron Microscopy (TEM)

ESCs were dissociated from the cell culture dish by trypsinisation and washed once in 1X PBS. 1.0–1.5 x10^6^ cells resuspended in 500 uL of PBS were transferred to a 1.5 mL sure-lock Eppendorf and spun down at 500 xg at 4◦C for 10 min. The supernatant was removed and replaced with a 2.5%/PBS glutaraldehyde solution. If the cell pellet was not firmly compacted at the bottom of the Eppendorf, it was spun down again at 4◦C at the following speeds, until cells were well compacted: 500 xg for 5 min, 1000 xg for 2 min, 2000 xg for 2 min, 4000 xg for 2 min, 8000 xg for 2 min, 12,000 xg for 5 min. The samples were then stored at 4◦C until ready to be processed. Right before processing, the pellet was gently dislodged from the Eppendorf to create a free moving pellet within the fixative solution. Electron microscopy (EM) staining was performed with reference to NCMIR Method for 3D electron microscopy^112^. All staining was performed in a fume hood. Briefly, the dislodged cell pellets were washed 5 times for 3 minutes with cold 1X PBS. Samples were then stained overnight in equal volumes of 3% potassium ferrocyanide and 4% aqueous osmium tetroxide solution. The next day, the samples were washed 3 times for 3 minutes with cold 1X PBS, and incubated in 1% tannic acid for 40 minutes. Pellets were then washed twice with 1X PBS and once in ultrapure water. This was followed by staining with 2% osmium tetroxide for 30 minutes and 1% uranyl acetate for 1 h. Pellets were then dehydrated in a serial incubation with increasing concentrations of EtOH (70% for 3 min, 90% for 3 min and twice in 100% for 10 min each). Following dehydration, samples were submerged in epoxy embedding medium and incubated at 60◦C until fully set. The samples were then trimmed using a razor blade before fixing to a metal stub using conductive epoxy adhesive. Finally, the sample block was polished with a Trim 90° diamond knife (Diatome) using the Leica EM UC7 Ultramicrotome, then 20 to 50 nm sections were cut using a diamond knife (Ultra 45° Diatome) and floated on an attached water bath. The sample was then lifted with 300 mesh copper grids with a thin carbon layer and the grid was dried on blotting paper. A Talos F200i Transmission Electron Microscope (ThermoFisher) operated at 200-kV acceleration voltage was used for micrograph collection. Micrographs were collected using the Flacon 3EC direct electron detector in integration mode. The cross-sections were imaged at magnification x28.000 with a final pixel size of 5.2Å and a -12 to -10m defocus with TFS EPU software. The total electron dose was 4e–/Å2/sec.

### Statistical analysis

Unless stated otherwise, each experiment was repeated at least three times, with at least three replicates per repeat. Statistical analyses were performed using the GraphPad Prism Software version 10.3.1. The detailed statistical analyses are described under each figure. Data is presented as mean ± SEM unless otherwise stated. When necessary, correction for multiple testing was implemented. Statistics indicated are * p < 0.05, ** p < 0.01, *** p < 0.001, **** p < 0.0001.

## Data availability

All data are available upon request if not already provided. Proteomics data have been uploaded to PRIDE, and are available at PXD074085, reviewer token z70KuXVGbzRb. Sequencing data are available at ENA, accession PRJEB107722. Processed data referenced above are presented in their respective supplementary materials.

## Acknowledgements

We thank members of the Percharde lab for project input and/or critical reading of the paper. We thank MRC LMS core facilities for their excellent service and support. Work in the Percharde lab is supported by a UKRI Future Leaders Fellowship (MC_EX_MR/X022560/1) and MRC core funding (MRC; MC_UP_1605/4). YX Low is supported by an A*STAR graduate fellowship.

## Author contribution

Conceptualization: MP, LF

Methodology: YXL, EA, RA, SV

Investigation: YXL, ED, EA, RA, SV, AM

Visualization: YXL

Supervision: MP, LF, MD

Writing—original draft: YXL, MP, LF Writing—review & editing: All authors

