## Supplementary Figures for "Mitochondria NAD^+^ transport couples metabolism to chromatin regulation and pluripotency exit"

**A**

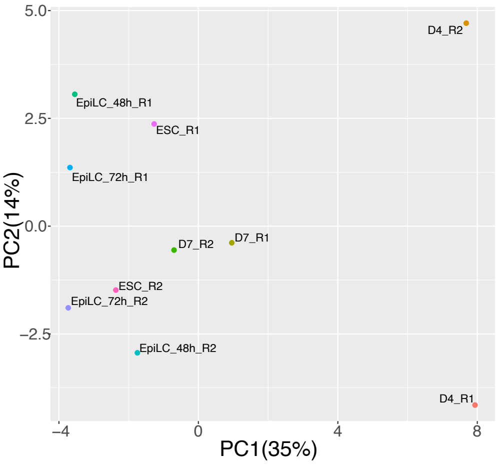


**B**

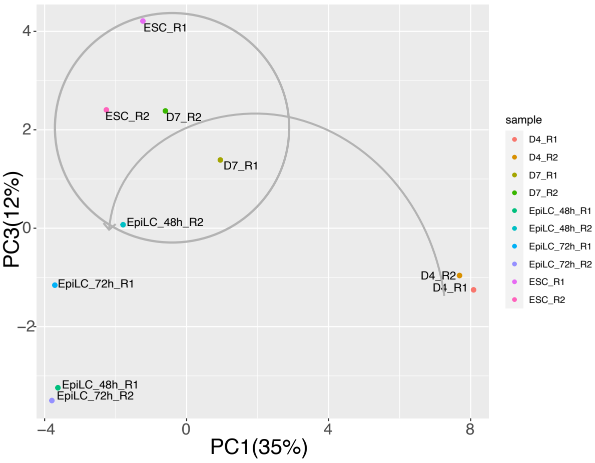


**C**

| Gene | Rank | Localisation | Substrate | Embryonic lethality |
|---|---|---|---|---|
| *Slc25a26* | 1 | Mitochondria | SAM/SAH | by E8.5 |
| *Slc22a28* | 2 | PM | $Fe^{2+}$ | Unknown |
| *Slc16a1* | 3 | PM | Monocarboxylates | by E18.5 |
| *Slc25a51* | 4 | Mitochondria | $NAD^{+}$ | Yes, Unknown stage |
| *Slc25a19* | 5 | Mitochondria | TPP | E9-9.5 to <E14 |
| *Slc35b1* | 6 | ER | ATP | Unknown |
| *Slc25a32* | 7 | Mitochondria | Tetrahydrofolate/$FAD^{+}$ | E9-9.5 to <E14 |
| *Slc22a29* | 8 | PM | Unknown | No |
| *Slc25a1* | 10 | Mitochondria | Citrate | preweaning lethality |
| *Slc39a9* | 11 | Golgi | $Zn^{2+}$ | Unknown |
| *Slc35b2* | 12 | Golgi | PAPs | Unknown |
| *Slc31a1* | 13 | Golgi; PM | $Cu^{2+}$;Cisplatin | No |
| *Slc6a19* | 14 | PM | Neutral amino acids | No |

PM: Plasma membrane; ER: endoplasmic reticulum; PAPs: adenosine 3'-phospho 5'-phosphosulfate

**D**

| Gene | Rank | Localisation | Substrate | Embryonic lethality |
|---|---|---|---|---|
| *Slc37a4* | 1 | ER | G6P | Unknown |
| *Slc11a1* | 5 | Granules; Phagosomes | $Fe^{2+}$ | Unknown |
| *Slc25a30* | 6 | Mitochondria | $PO_4^{3-}$; $S_2O_3^{2-}$; $SO_3^{2-}$; $SO_4^{2-}$ | No |
| *Slc25a13* | 9 | Mitochondria | Aspartic acid | No |
| *Slc6a20a* | 10 | PM | Proline; Glycine | No |
| *Slc6a9* | 12 | PM | Glycine | by E18.5 |
| *Slc25a10* | 13 | Mitochondria | Malate; Succinate | E9-9.5 to <E14 |

PM: Plasma membrane; ER: endoplasmic reticulum; G6P: glucose-6-phosphate

**E**

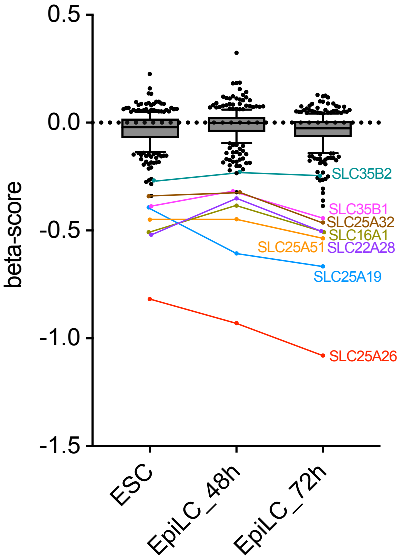

Supplemental Figure 1. **(A)** and **(B)** PCA plots of the top 3 PCs demonstrate that the cell states cluster according to *in vivo* developmental trajectories from pre-implantation epiblast (2i/LIF ESCs) to peri-implantation epiblast (EpiLCs) stage. **(C)** Summary of top ESC and **(D)** EpiLC SLCs candidates that were shortlisted for downstream validation. **(E)** Beta-score changes in select labelled SLCs during ESC to EpiLC differentiations.

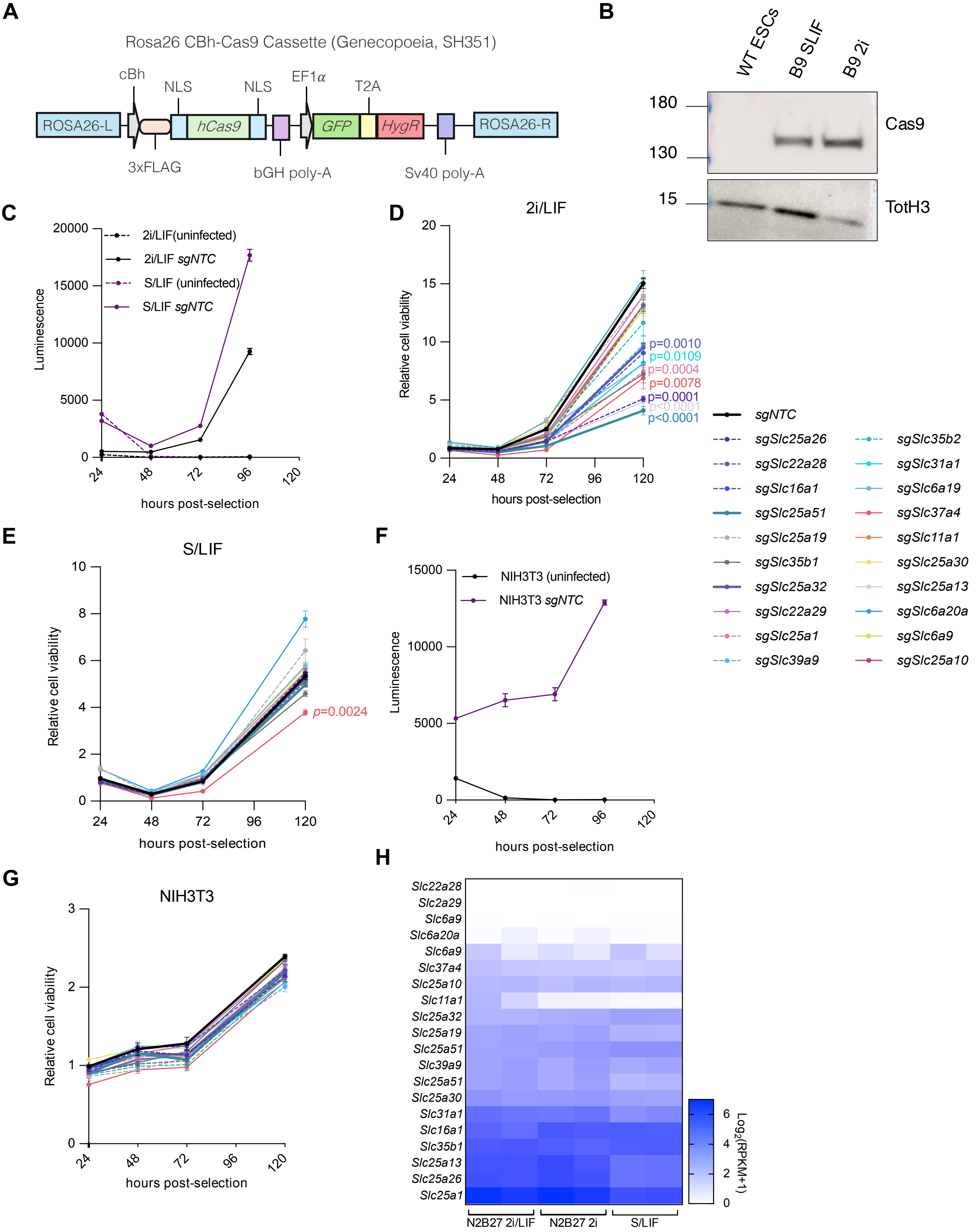

A
Rosa26 CBh-Cas9 Cassette (Genecopoeia, SH351)
ROSA26-L
cBh
3xFLAG
NLS
*hCas9*
NLS
bGH poly-A
EF1α
*GFP*
T2A
*HygR*
Sv40 poly-A
ROSA26-R
B
WT ESCs
B9 SLIF
B9 2i
180
130
Cas9
15
TotH3
C
Luminescence
20000
15000
10000
5000
0
24 48 72 96 120
hours post-selection
2i/LIF(uninfected)
2i/LIF *sgNTC*
S/LIF (uninfected)
S/LIF *sgNTC*
D
2i/LIF
Relative cell viability
20
15
10
5
0
24 48 72 96 120
hours post-selection
p=0.0010
p=0.0109
p=0.0004
p=0.0078
p=0.0001
p<0.0001
p<0.0001
*sgNTC*
*sgSlc25a26*
*sgSlc22a28*
*sgSlc16a1*
*sgSlc25a51*
*sgSlc25a19*
*sgSlc35b1*
*sgSlc25a32*
*sgSlc22a29*
*sgSlc25a1*
*sgSlc39a9*
*sgSlc35b2*
*sgSlc31a1*
*sgSlc6a19*
*sgSlc37a4*
*sgSlc11a1*
*sgSlc25a30*
*sgSlc25a13*
*sgSlc6a20a*
*sgSlc6a9*
*sgSlc25a10*
E
S/LIF
Relative cell viability
10
8
6
4
2
0
24 48 72 96 120
hours post-selection
*p*=0.0024
F
Luminescence
15000
10000
5000
0
24 48 72 96 120
hours post-selection
NIH3T3 (uninfected)
NIH3T3 *sgNTC*
G
NIH3T3
Relative cell viability
3
2
1
0
24 48 72 96 120
hours post-selection
H
*Slc22a28*
*Slc2a29*
*Slc6a9*
*Slc6a20a*
*Slc6a9*
*Slc37a4*
*Slc25a10*
*Slc11a1*
*Slc25a32*
*Slc25a19*
*Slc25a51*
*Slc39a9*
*Slc25a51*
*Slc25a30*
*Slc31a1*
*Slc16a1*
*Slc35b1*
*Slc25a13*
*Slc25a26*
*Slc25a1*
N2B27 2i/LIF
N2B27 2i
S/LIF
6
4
2
0
$Log_2$(RPKM+1)

Supplemental Figure 2. **(A)** Schematic of *hCas9* (human codon optimised Cas9) knock-in cassette targeted to *Rosa26* locus. **(B)** Western blot validating Cas9 expression in ESC clone B9 in under both S/LIF and 2i/LIF culture conditions. Cas9 expression of B9 ESCs in culture was regularly confirmed via western blot. **(C)** Cell viability of control 2i/LIF and S/LIF ESCs throughout the course of puromycin selection. ESCs transduced with sgNTC lentivirus begin to recover 48h post-selection and expectedly, uninfected cells do not survive selection. Raw luminescence values quantified by Cell Titer Glo 2.0 are plotted. Relative viability of individual SLC knockouts in comparison to sgNTC controls in **(D)** 2i/LIF and **(E)** S/LIF. **(F)** Cell viability of control NIH3T3s throughout the course of puromycin selection. NIH3T3s transduced with sgNTC lentivirus begin to recover 48h post-selection and expectedly, uninfected cells do not survive selection. Raw luminescence values quantified by Cell Titer Glo 2.0 are plotted. **(G)** Relative viability of individual SLC knockouts in comparison to sgNTC controls in NIH3T3 conditions. **(H)** mRNA expression levels of SLC candidates under various ESC culture conditions suggest no significant differences in expression across culture conditions. RNA-seq data from Hackett et al., (2017)[41] was analysed and the expression data is plotted as $Log_2(RPKM+1)$. Accession: GSE98517. For all viability experiments, data for one repeat was plotted as mean $\pm$ sem, including 3-4 biological replicates, representative of N=3 experiments. Statistical significance at 120h was calculated with two-way ANOVA followed by Dunnett’s multiple comparisons test.

**A**

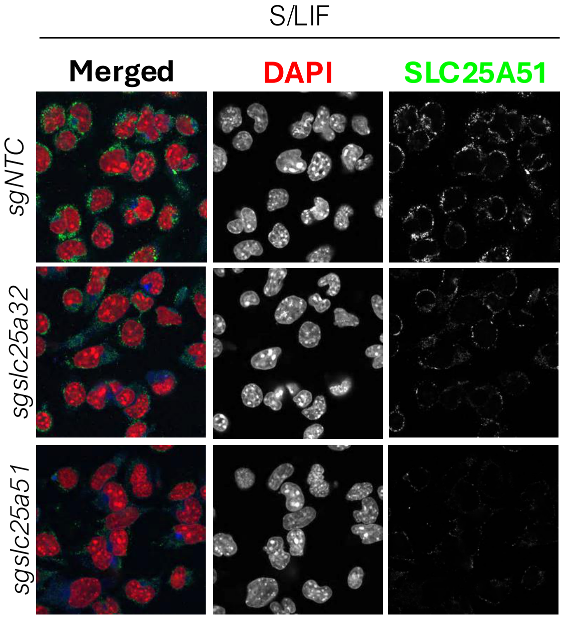

S/LIF
Merged
DAPI
SLC25A51
sgNTC
sgslc25a32
sgslc25a51


**B**

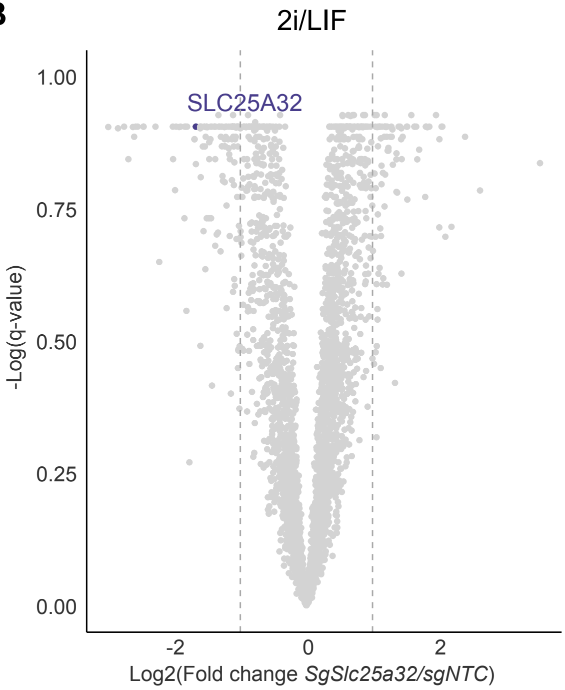

2i/LIF
SLC25A32
-Log(q-value)
1.00
0.75
0.50
0.25
0.00
-2
0
2
Log2(Fold change SgSlc25a32/sgNTC)

Supplemental Figure 3. **(A)** Representative immunofluorescence images confirming SLC25A51 KO in S/LIF ESCs. Data presented is representative of N=3 biological repeats, with at least 100 cells per replicate. At least 100 cells were imaged per condition. **(B)** Proteomics on bulk ESCs validating SLC25A32 KO.

### Supplemental 4



## A

WT locus

*sgSLC25A51 (#A11)*

*sgSLC25A51 (#C9)*

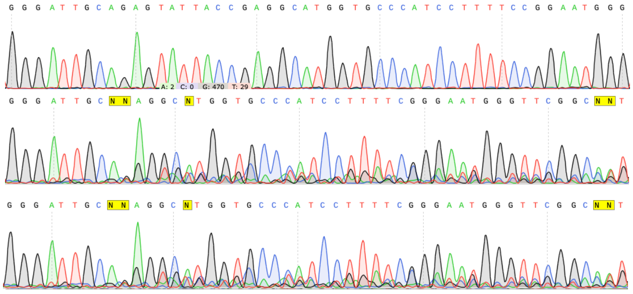


| | INDEL | Knockout score (%) | Frameshift (%) |
|---|---|---|---|
| **#A11** | -10<br>-16 | 92 | 100 |
| **#C9** | -10<br>1 | 91 | 100 |

## B

*sgNTC*

| Score | Expect | Method | Identities | Positives | Gaps | Frame |
|---|---|---|---|---|---|---|
| 198 bits(503) | 2e-64 | Compositional matrix adjust. | 95/95(100%) | 95/95(100%) | 0/95(0%) | +2 |

```
Query  5    VSSAPEFATRSVAALLAGTTEAILTPFERVQTLLQDHKHHDKFTNTYQAFRALRCHGIAE  184
Sbjct  113  ............................................................  172

Query  185  YYRGMVPILFRNGFGNVLFFGLRGPIKESLPTATT  289
Sbjct  173  ...................................  207
```

*sgSLC25A51 (#A11)*

| Score | Expect | Method | Identities | Positives | Gaps | Frame |
|---|---|---|---|---|---|---|
| 123 bits(308) | 2e-34 | Compositional matrix adjust. | 59/62(95%) | 60/62(96%) | 0/62(0%) | +1 |

```
Query  1    VSSAPEFATRSVAALLAGTTEAILTPFERVQTLLQDHKHHDKFTNTYQAFRALRCHGIAX  180
Sbjct  113  ...........................................................E  172

Query  181  AW  186
Sbjct  173  YY  174
```

*sgSLC25A51 (#C9)*

| Score | Expect | Method | Identities | Positives | Gaps | Frame |
|---|---|---|---|---|---|---|
| 122 bits(305) | 7e-34 | Compositional matrix adjust. | 59/68(87%) | 60/68(88%) | 0/68(0%) | +1 |

```
Query  1    KXVXSAPEFAXRSVAALLAGTTEAILTPFERVQTLLQDHKHHDKFTNTYQAFRALRCHGI  180
Sbjct  111  .H.S......T.................................................  170

Query  181  AXXWXXSV  204
Sbjct  171  .EYYRGM.  178
```

Supplemental Figure 4. **(A)** Alignments of translated product to the wildtype sequence show that both #A11 and #C9 showed point mutations at cardiolipin binding site 3, which renders the translated proteins non-functional.

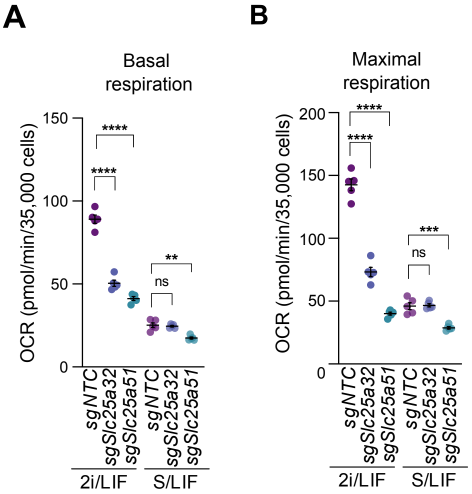

A
Basal respiration
OCR (pmol/min/35,000 cells)
150
100
50
0
****
****
**
ns
sgNTC
sgSlc25a32
sgSlc25a51
sgNTC
sgSlc25a32
sgSlc25a51
2i/LIF
S/LIF
B
Maximal respiration
OCR (pmol/min/35,000 cells)
200
150
100
50
0
****
****
***
ns
sgNTC
sgSlc25a32
sgSlc25a51
sgNTC
sgSlc25a32
sgSlc25a51
2i/LIF
S/LIF

Supplemental Figure 5. (**A and B)** Graphical presentations of basal respiration and maximal respiration rates as measured by the mitochondria stress test. Data are shown as mean $\pm$ sem, N= 3-4 biological replicates of a representative of N=4 experiments. Statistical significance was determined by one-way ANOVA with Šidák’s multiple comparisons test, relative to sgNTC.

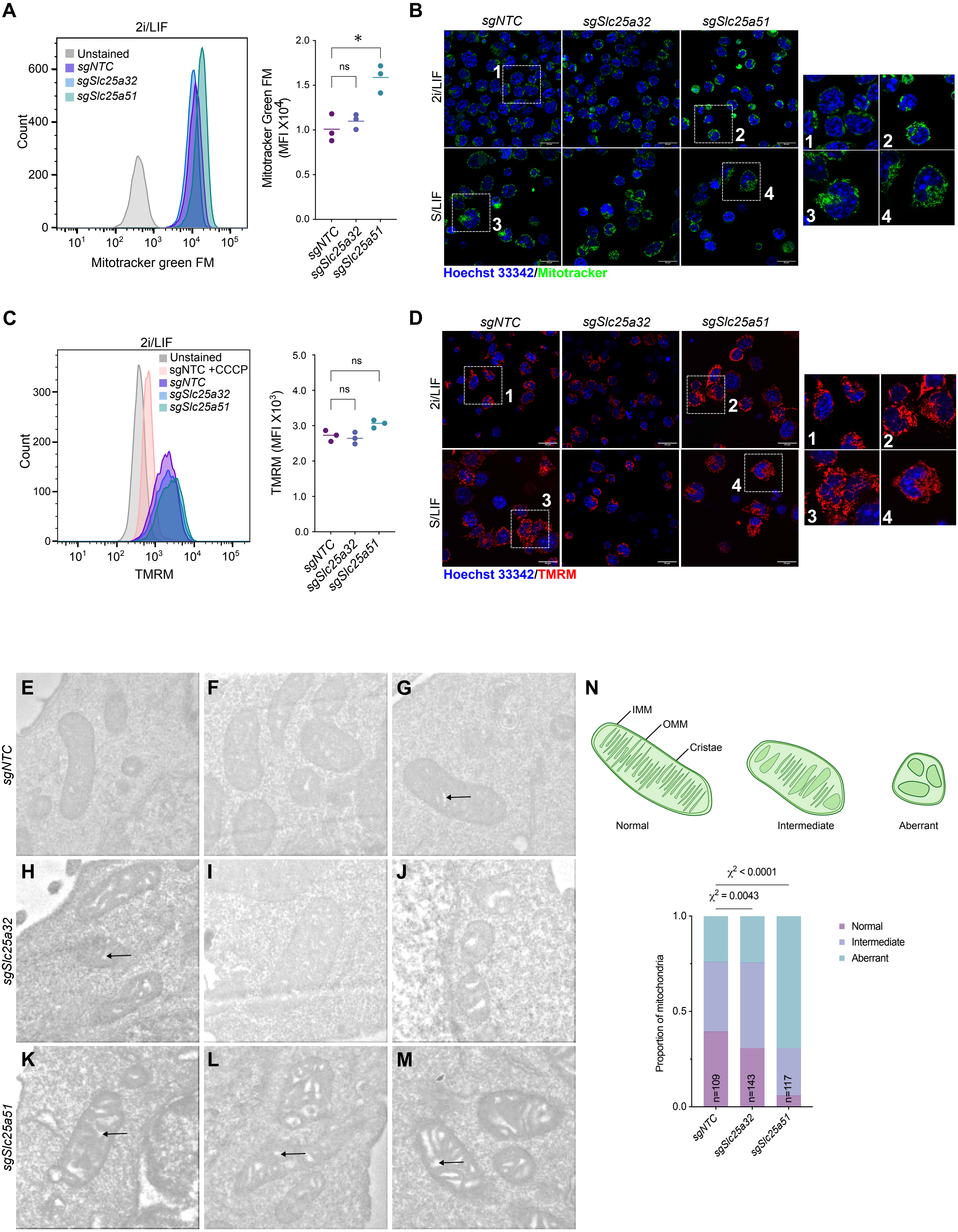

A
2i/LIF
Unstained
sgNTC
sgSlc25a32
sgSlc25a51
Count
0
200
400
600
$10^1$
$10^2$
$10^3$
$10^4$
$10^5$
Mitotracker green FM
Mitotracker Green FM (MFI $X10^4$)
0.0
0.5
1.0
1.5
2.0
ns
*
sgNTC
sgSlc25a32
sgSlc25a51
B
sgNTC
sgSlc25a32
sgSlc25a51
2i/LIF
S/LIF
1
2
3
4
1
2
3
4
Hoechst 33342/Mitotracker
C
2i/LIF
Unstained
sgNTC +CCCP
sgNTC
sgSlc25a32
sgSlc25a51
Count
0
100
200
300
$10^1$
$10^2$
$10^3$
$10^4$
$10^5$
TMRM
TMRM (MFI $X10^3$)
0.0
1.0
2.0
3.0
4.0
5.0
ns
ns
sgNTC
sgSlc25a32
sgSlc25a51
D
sgNTC
sgSlc25a32
sgSlc25a51
2i/LIF
S/LIF
1
2
3
4
1
2
3
4
Hoechst 33342/TMRM
sgNTC
E
F
G
sgSlc25a32
H
I
J
sgSlc25a51
K
L
M
N
IMM
OMM
Cristae
Normal
Intermediate
Aberrant
$\chi^2 < 0.0001$
$\chi^2 = 0.0043$
Proportion of mitochondria
0.0
0.5
1.0
n=109
n=143
n=117
sgNTC
sgSlc25a32
sgSlc25a51
Normal
Intermediate
Aberrant

Supplemental Figure 6. **(A)** (LEFT) Representative histogram of flow cytometry analysis for Mitotracker Green FM fluorescence. (RIGHT) MFI of MitoTracker Green signal by flow cytometry. **(B)** Representative live cell images of ESCs stained with Mitotracker green FM reveals abnormal mitochondria clustering in SLC25A51 KOs under 2i/LIF condition. White arrow points to abnormal mitochondria morphology in SLC25A51 KO. Scale bar = 20 μm. **(C)** (LEFT) Representative histogram of flow cytometry analysis for TMRM fluorescence. (RIGHT) MFI of TMRM signal by flow cytometry. **(D)** Representative live cell images of ESCs stained with TMRM confirms that mitochondria of SLC KOs accumulate the dye to a similar extent as sgNTCs, verifying that MMP is not perturbed in SLC KOs. Scale bar = 20 μm. For **(A)** and **(B)**, N=3 experiments. Statistical testing was performed with a one-way ANOVA (Kruskal-Wallis test). For **(C)** and **(D)**, N=2 experiments. Representative transmission electron micrographs of mitochondria from **(E-G)** sgNTCs, **(H-J)** sgSlc25a32 and **(K-M)** sgSlc25a51. **(N)** (TOP) Schematic representation of mitochondria highlighting the characteristics of normal intermediate and aberrant mitochondria. (BOTTOM) Quantification of proportion of mitochondria across conditions. At least 100 mitochondria from 10 cells were quantified per condition. All flow cytometry and live cell imaging experiments were repeated twice (N=2 biological repeats). All live cell imaging samples were imaged at 40X under oil immersion, and at least 100 cells were captured for each condition. At least 10,000 cells were analysed for all flow cytometry analysis experiments. IMM: Inner mitochondrial membrane; OMM: Outer mitochondrial membrane; MFI: Mean fluorescence intensity. For **(E-M)**, images were captured at 28,000X magnification.

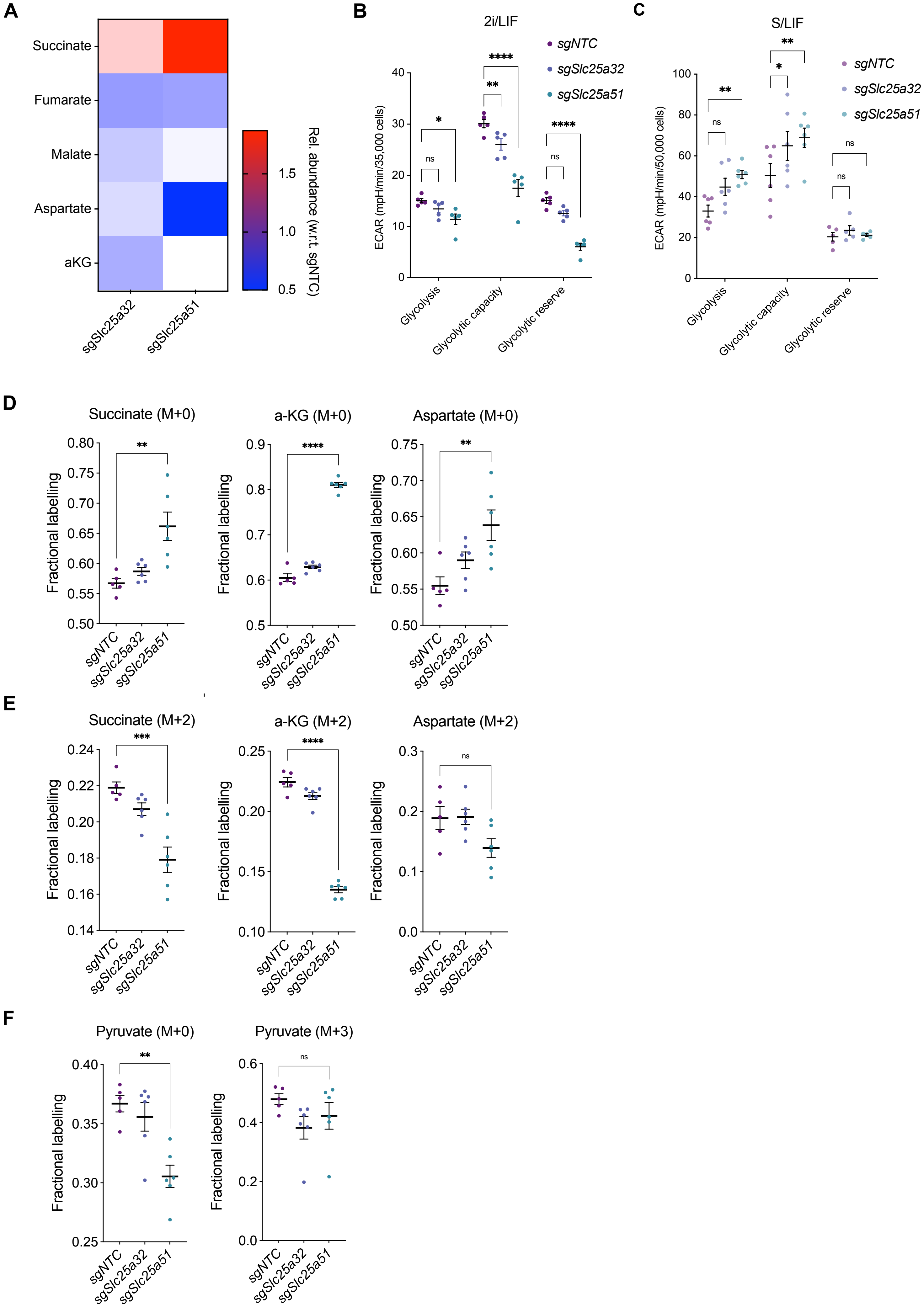

A
Succinate
Fumarate
Malate
Aspartate
aKG
sgSlc25a32
sgSlc25a51
1.5
1.0
0.5
Rel. abundance (w.r.t. sgNTC)
B
2i/LIF
sgNTC
sgSlc25a32
sgSlc25a51
ECAR (mpH/min/35,000 cells)
40
30
20
10
0
ns
*
**
****
ns
****
Glycolysis
Glycolytic capacity
Glycolytic reserve
C
S/LIF
sgNTC
sgSlc25a32
sgSlc25a51
ECAR (mpH/min/50,000 cells)
100
80
60
40
20
0
ns
**
*
**
ns
ns
Glycolysis
Glycolytic capacity
Glycolytic reserve
D
Succinate (M+0)
Fractional labelling
0.80
0.75
0.70
0.65
0.60
0.55
0.50
**
sgNTC
sgSlc25a32
sgSlc25a51
a-KG (M+0)
Fractional labelling
0.9
0.8
0.7
0.6
0.5
****
sgNTC
sgSlc25a32
sgSlc25a51
Aspartate (M+0)
Fractional labelling
0.75
0.70
0.65
0.60
0.55
0.50
**
sgNTC
sgSlc25a32
sgSlc25a51
E
Succinate (M+2)
Fractional labelling
0.24
0.22
0.20
0.18
0.16
0.14
***
sgNTC
sgSlc25a32
sgSlc25a51
a-KG (M+2)
Fractional labelling
0.25
0.20
0.15
0.10
****
sgNTC
sgSlc25a32
sgSlc25a51
Aspartate (M+2)
Fractional labelling
0.3
0.2
0.1
0.0
ns
sgNTC
sgSlc25a32
sgSlc25a51
F
Pyruvate (M+0)
Fractional labelling
0.40
0.35
0.30
0.25
**
sgNTC
sgSlc25a32
sgSlc25a51
Pyruvate (M+3)
Fractional labelling
0.6
0.4
0.2
0.0
ns
sgNTC
sgSlc25a32
sgSlc25a51

Supplemental Figure 7. **(A)** relative absolute abundance (with respect to sgNTC) of indicated TCA metabolites. Statistical testing was performed with two-way ANOVA with corrections for multiple comparisons with Dunnett’s test. All comparisons were non-significant. (**B and C)** Graphical presentations of glycolysis, glycolytic capacity and glycolytic reserve as measured by the glycolytic stress test. N= 3-4 biological replicates of a representative of N=4 experiments. Statistical significance was calculated with two-way ANOVA followed by Dunnett's multiple comparisons test. **(D)** M+0 and **(E)** M+2 isotopologue ratios of TCA cycle intermediates based on $^{13}C_6$[U-Glc] labelling. **(F)** M+0 and M+3 isotopologue ratios of pyruvate from $^{13}C_6$[U-Glc] labelling. Data are shown as mean $\pm$ sem, 3-4 biological replicates, representative of N=2 experiments.

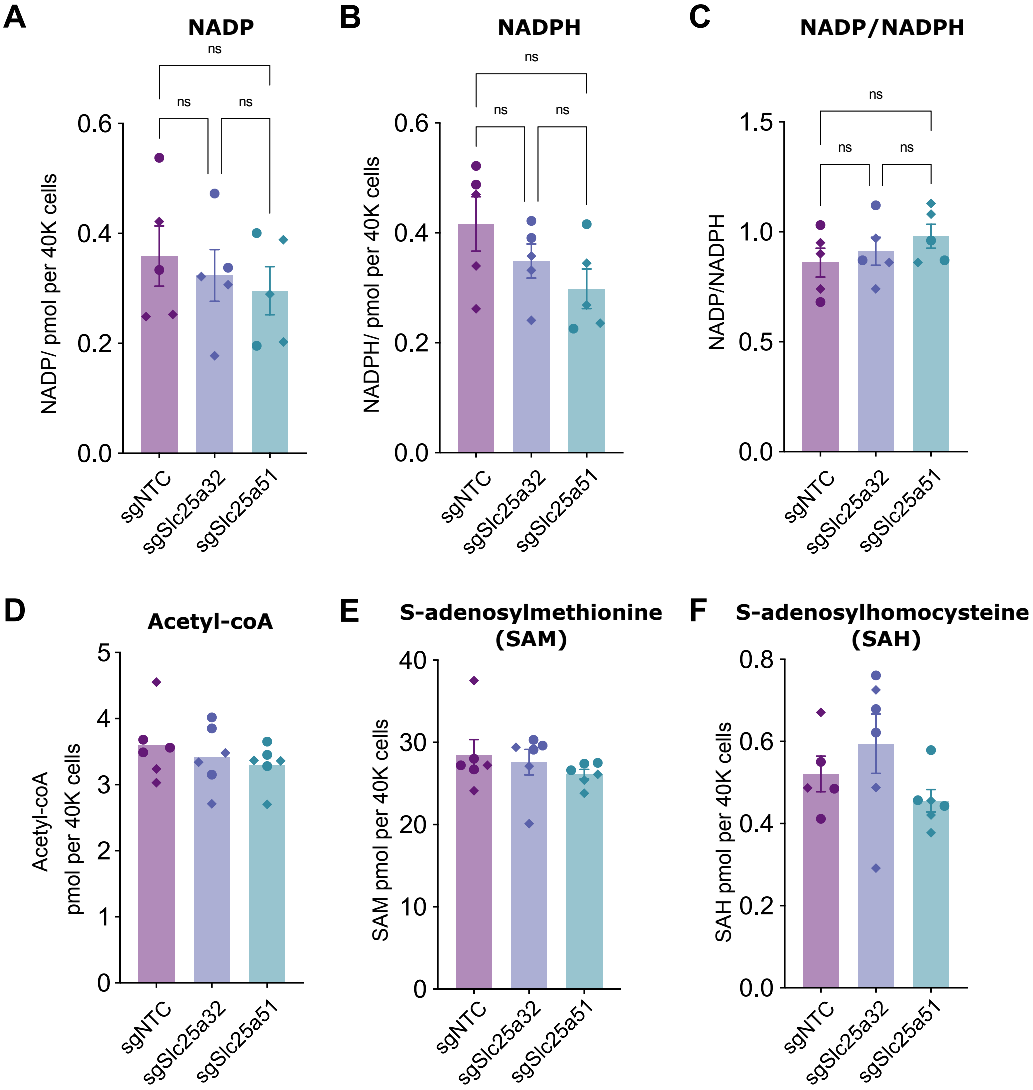

A
NADP
NADP/ pmol per 40K cells
0.6
0.4
0.2
0.0
ns
ns
ns
sgNTC
sgSlc25a32
sgSlc25a51
B
NADPH
NADPH/ pmol per 40K cells
0.6
0.4
0.2
0.0
ns
ns
ns
sgNTC
sgSlc25a32
sgSlc25a51
C
NADP/NADPH
NADP/NADPH
1.5
1.0
0.5
0.0
ns
ns
ns
sgNTC
sgSlc25a32
sgSlc25a51
D
Acetyl-coA
Acetyl-coA pmol per 40K cells
5
4
3
2
1
0
sgNTC
sgSlc25a32
sgSlc25a51
E
S-adenosylmethionine (SAM)
SAM pmol per 40K cells
40
30
20
10
0
sgNTC
sgSlc25a32
sgSlc25a51
F
S-adenosylhomocysteine (SAH)
SAH pmol per 40K cells
0.8
0.6
0.4
0.2
0.0
sgNTC
sgSlc25a32
sgSlc25a51

Supplemental Figure 8. LC-MS quantifications of **(A**) $NADP+$, **(B)** NADPH, **(C)** NADP/NADPH **(D)** Acetyl-coA, **(E)** SAM and **(F)** SAH. Data is presented as mean of 2 experiments, each with N=2-3 biological replicates. The data points for each repeat are labelled with different shapes. SAM: S-adenosyl methionine; SAH: S-adenosyl-L-homocysteine.

**A**

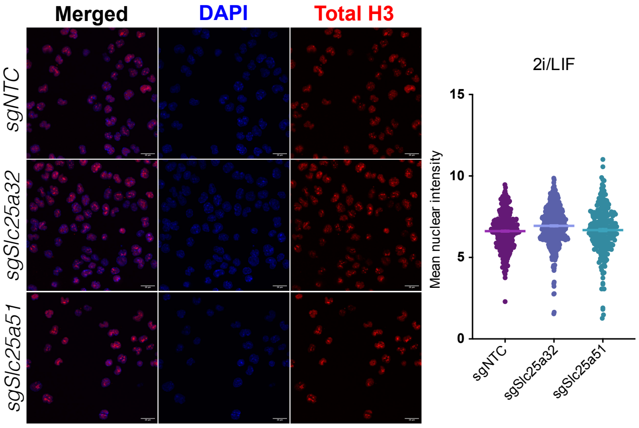

Merged
DAPI
Total H3
sgNTC
sgSlc25a32
sgSlc25a51
2i/LIF
Mean nuclear intensity
15
10
5
0
sgNTC
sgSlc25a32
sgSlc25a51


**B**

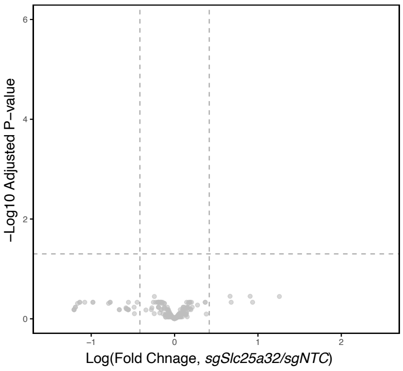

−Log10 Adjusted P-value
6
4
2
0
−1
0
1
2
Log(Fold Chnage, sgSlc25a32/sgNTC)


**C**

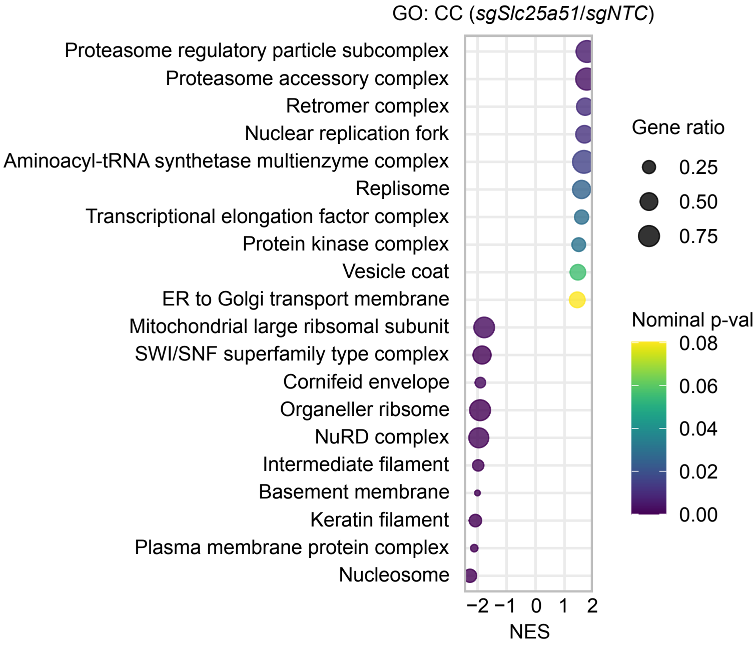

GO: CC (sgSlc25a51/sgNTC)
Proteasome regulatory particle subcomplex
Proteasome accessory complex
Retromer complex
Nuclear replication fork
Aminoacyl-tRNA synthetase multienzyme complex
Replisome
Transcriptional elongation factor complex
Protein kinase complex
Vesicle coat
ER to Golgi transport membrane
Mitochondrial large ribsomal subunit
SWI/SNF superfamily type complex
Cornifeid envelope
Organeller ribsome
NuRD complex
Intermediate filament
Basement membrane
Keratin filament
Plasma membrane protein complex
Nucleosome
−2
−1
0
1
2
NES
Gene ratio
0.25
0.50
0.75
Nominal p-val
0.08
0.06
0.04
0.02
0.00


**D**

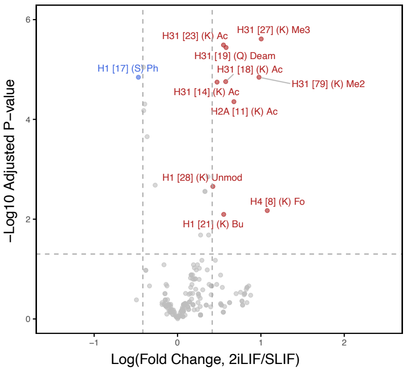

−Log10 Adjusted P-value
6
4
2
0
−1
0
1
2
Log(Fold Change, 2iLIF/SLIF)
H1 [17] (S) Ph
H31 [23] (K) Ac
H31 [27] (K) Me3
H31 [19] (Q) Deam
H31 [18] (K) Ac
H31 [79] (K) Me2
H31 [14] (K) Ac
H2A [11] (K) Ac
H1 [28] (K) Unmod
H4 [8] (K) Fo
H1 [21] (K) Bu

Supplemental Figure 9. **(A)** (LEFT) Representative total H3 immunofluorescence images and (RIGHT) quantification of mean nuclear intensity per cell for each condition. Cells were imaged on the Leica SP8 at 40X under oil immersion. Representative of N=3 experiments and at least 100 cells per condition were quantified. **(B)** Differential histone usage analysis between sgSlc25a32 KO and sgNTC showing no significant change in histone modifications upon SLC25A32 loss. **(C)** The top 20 Cellular Components (CC) enriched in GO analysis of proteins that were significantly and differentially expressed in sgSlc25a51 over sgNTC conditions. In particular, nucleosome components (including H1 linkers) are depleted. (Nominal p-val $< 0.05$). **(D)** Differential histone usage analysis between sgNTC 2i/ LIF and sgNTC S/LIF. Adjusted p-value $< 0.05$ and $Log_2$(Foldchange) $> 0.5$. Colour-coding: grey–statistically insignificant modifications; blue–lower usage in sgNTC 2i/LIF; red–higher usage in sgNTC 2i/LIF.

**A**

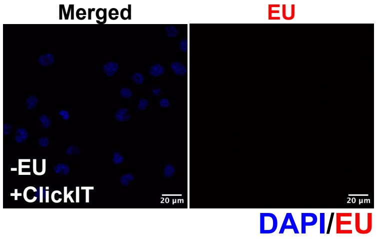

Merged
EU
-EU
+ClickIT
20 μm
20 μm
DAPI/EU


**B**

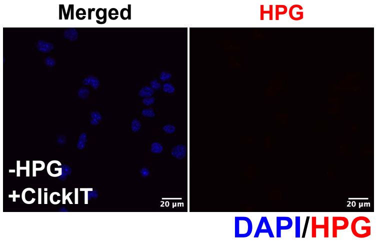

Merged
HPG
-HPG
+ClickIT
20 μm
20 μm
DAPI/HPG


**C**

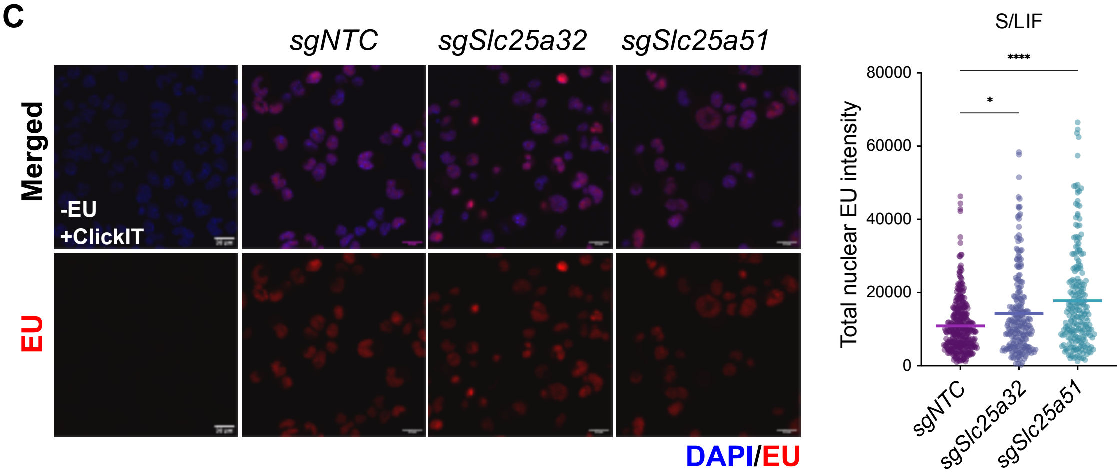

sgNTC
sgSlc25a32
sgSlc25a51
Merged
-EU
+ClickIT
EU
DAPI/EU
S/LIF
Total nuclear EU intensity
80000
60000
40000
20000
0
****
*
sgNTC
sgSlc25a32
sgSlc25a51


**D**

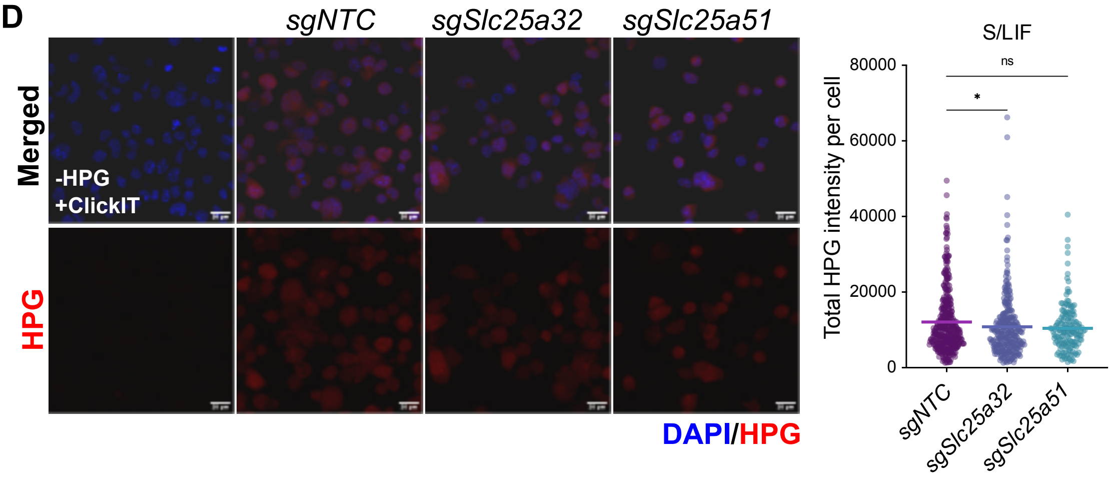

sgNTC
sgSlc25a32
sgSlc25a51
Merged
-HPG
+ClickIT
HPG
DAPI/HPG
S/LIF
Total HPG intensity per cell
80000
60000
40000
20000
0
ns
*
sgNTC
sgSlc25a32
sgSlc25a51

Supplemental Figure 10. Representative immunofluorescence images of negative controls for the nascent **(A)** transcription and **(B)** translation Click-IT EU and HPG assays in 2i/LIF ESCs. Samples that were not incubated with EU or HPG were similarly subjected to the ClickIT chemistry to confirm that the fluorescent signals observed were a consequence of EU or HPG incorporation. Representative immunofluorescence images and quantification of nascent **(C)** transcription and **(D)** translation by Click-IT EU and HPG assays respectively, in S/LIF ESCs. Data are representative of N=3 biological repeats and at least 100 cells per condition was quantified. Statistical testing was performed with a one-way ANOVA (Kruskal-Wallis test).

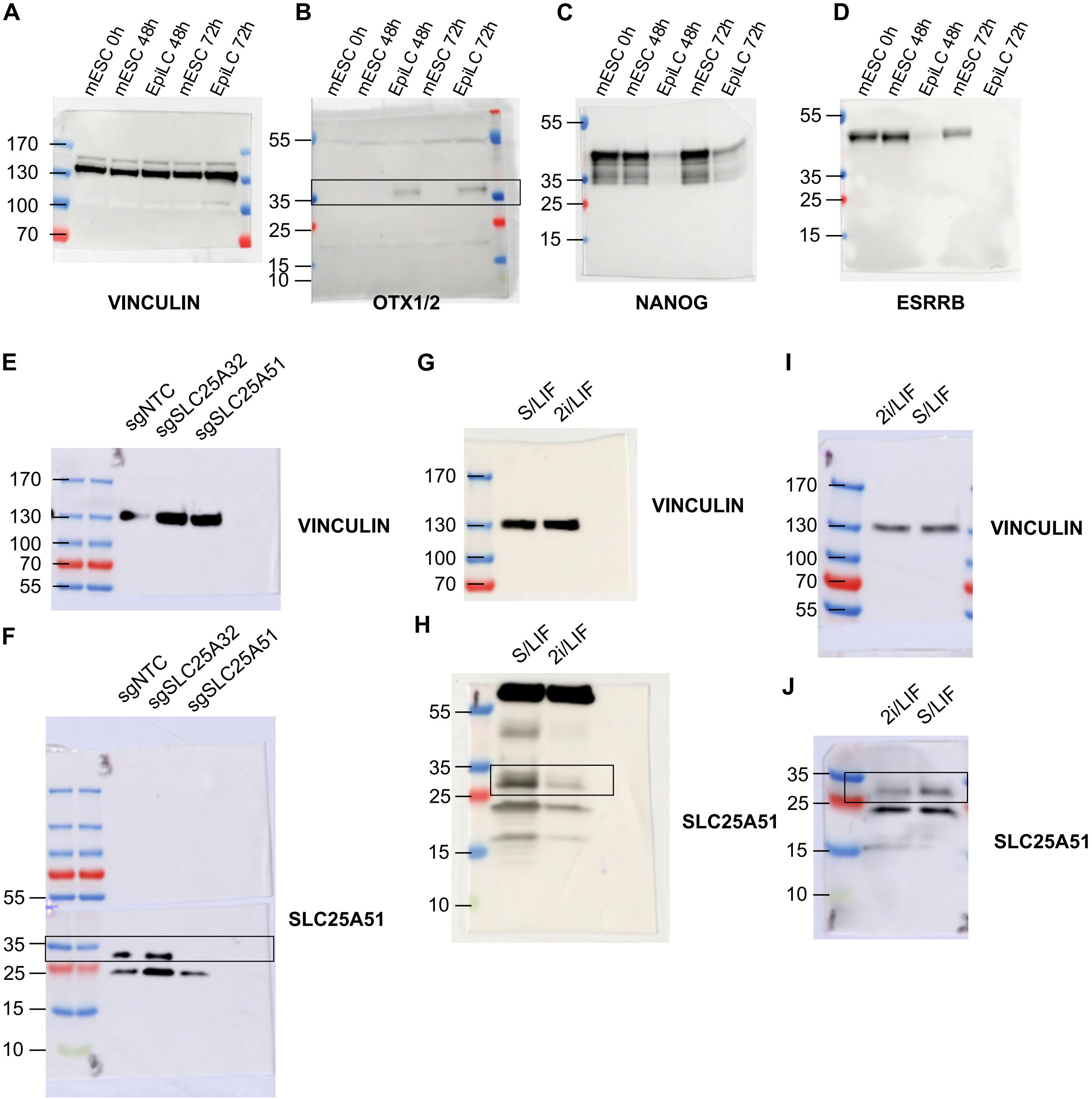

A
mESC 0h
mESC 48h
EpiLC 48h
mESC 72h
EpiLC 72h
170
130
100
70
VINCULIN
B
mESC 0h
mESC 48h
EpiLC 48h
mESC 72h
EpiLC 72h
55
35
25
15
10
OTX1/2
C
mESC 0h
mESC 48h
EpiLC 48h
mESC 72h
EpiLC 72h
55
35
25
15
NANOG
D
mESC 0h
mESC 48h
EpiLC 48h
mESC 72h
EpiLC 72h
55
35
25
15
ESRRB
E
sgNTC
sgSLC25A32
sgSLC25A51
170
130
100
70
55
VINCULIN
F
sgNTC
sgSLC25A32
sgSLC25A51
55
35
25
15
10
SLC25A51
G
S/LIF
2i/LIF
170
130
100
70
VINCULIN
H
S/LIF
2i/LIF
55
35
25
15
10
SLC25A51
I
2i/LIF
S/LIF
170
130
100
70
55
VINCULIN
J
2i/LIF
S/LIF
35
25
15
10
SLC25A51

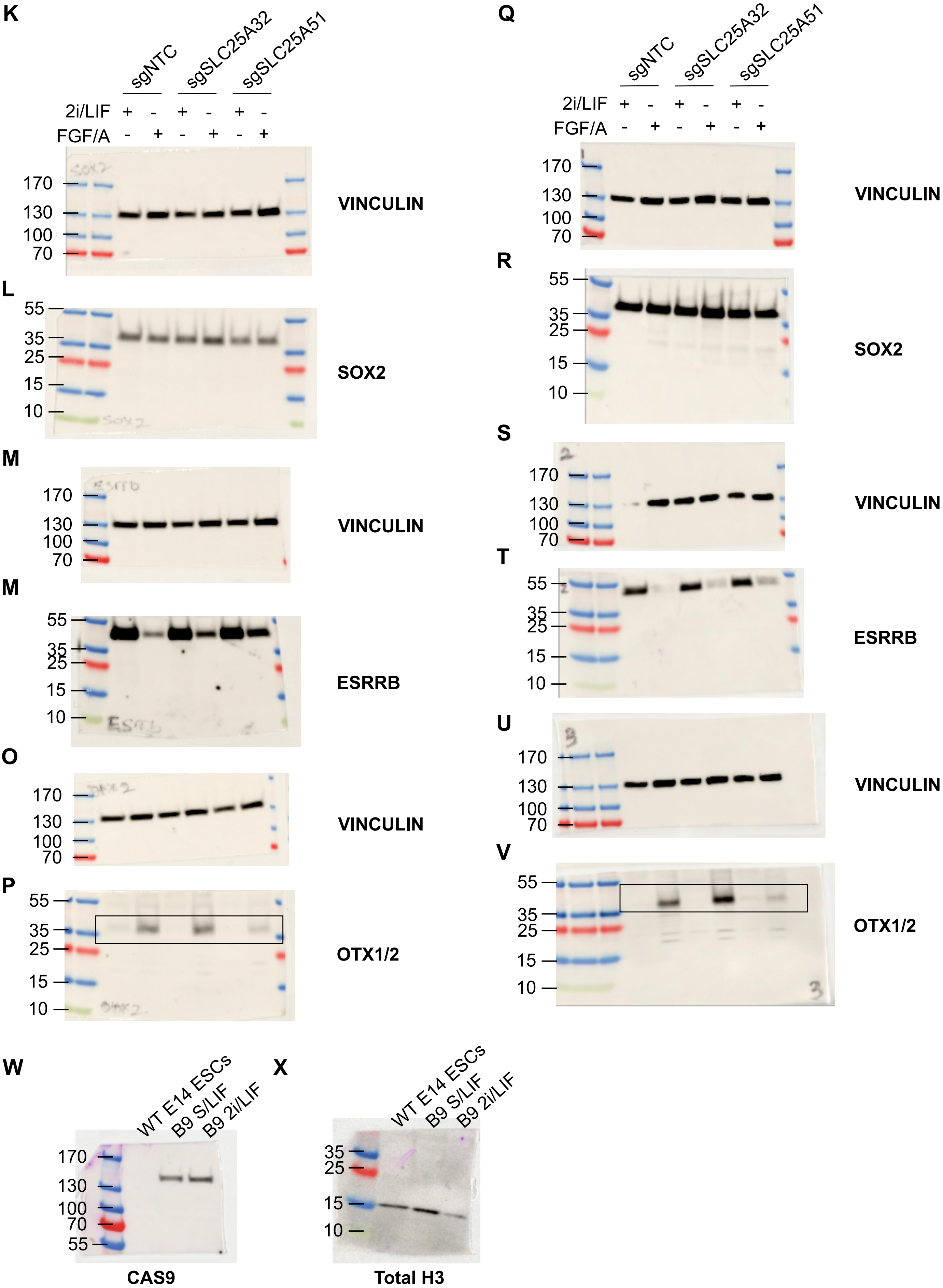
K
sgNTC
sgSLC25A32
sgSLC25A51
2i/LIF + - + - + -
FGF/A - + - + - +
SOX2
170
130
100
70
VINCULIN
L
55
35
25
15
10
SOX2
SOX2
M
Esrrb
170
130
100
70
VINCULIN
M
55
35
25
15
10
Esrrb
ESRRB
O
170
130
100
70
VINCULIN
P
55
35
25
15
10
OTX1/2
Q
sgNTC
sgSLC25A32
sgSLC25A51
2i/LIF + - + - + -
FGF/A - + - + - +
170
130
100
70
VINCULIN
R
55
35
25
15
10
SOX2
S
2
170
130
100
70
VINCULIN
T
2
55
35
25
15
10
ESRRB
U
3
170
130
100
70
VINCULIN
V
55
35
25
15
10
3
OTX1/2
W
WT E14 ESCs
B9 S/LIF
B9 2i/LIF
170
130
100
70
55
CAS9
X
WT E14 ESCs
B9 S/LIF
B9 2i/LIF
35
25
15
10
Total H3

Supplemental Figure 11. Uncropped western blots. **(A-D)** Blots of changes in protein levels of naïve pluripotency factors (NANOG and ESRRB) and early post-implantation factor OTX1/2 during ESC (2i/LIF) differentiation into EpiLCs (FGF/A) for 48 and 72 h. VINCULIN was used as a loading control. Main figure 1B. **(E and F)** Blot of SLC25A51 in bulk cells from sgNTC, sgSlc25a32 and sgSlc25a51 lentiviral knockouts. Vinculin was used as a loading control. Main figure 2D. Blots of repeats **(G and H)** 1 and **(I and J)** 2 comparing SLC25A51 protein levels between E14 ESCs cultured in 2i/LIF and S/LIF. VINCULIN was used as a loading control. Main figure 3C. **(K-P)** Repeats 1 and **(Q-V)** 2 western blots of changes in general (SOX2), naïve (ESRRB) and formative (OTX1/2) pluripotency markers upon differentiation of sgNTC, sgSlc25a32 and sgSlc25a51 from ESCs to EpiLCs for 48 h. VINCULIN was used as a loading control for all blots. Main figure 5L. **(W and X)** Western blot to validate the expression of Cas9 from *Rosa26* locus in B9 clones cultured in S/LIF and 2i/LIF conditions. Wildtype E14 cells were used as a negative control. Total H3 was used as a loading control.

### Supplemental 12



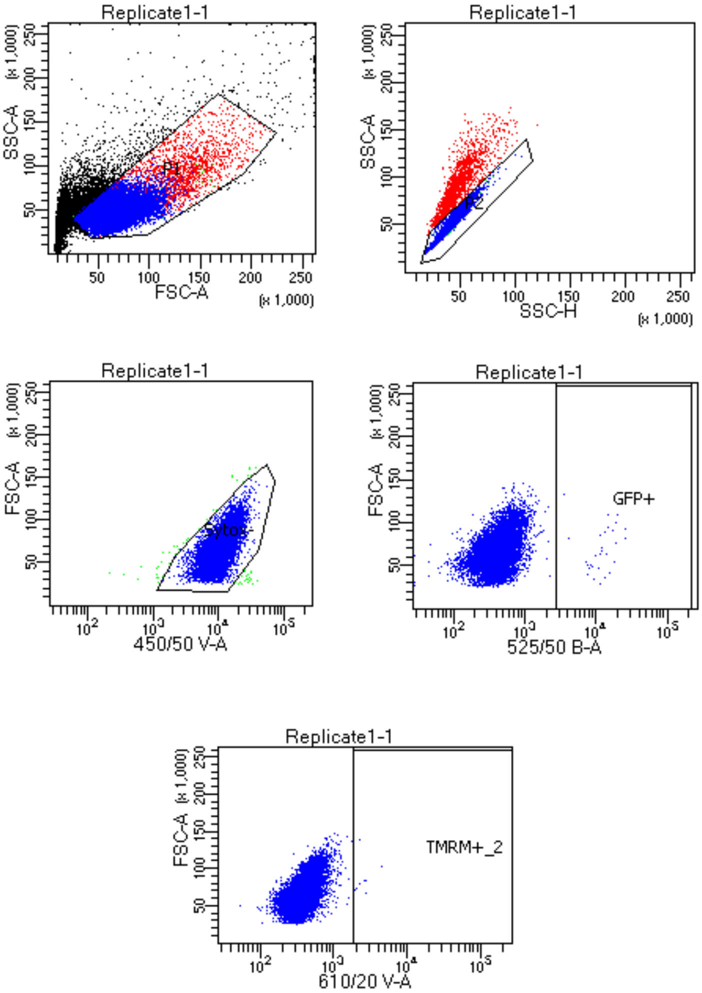

Supplemental Figure 12. Gating strategy for Flow cytometry analysis (Supplemental Fig. 6A and C). Wildtype E14 mESCs were used to set up the gates for TMRM and MitoTracker Green FM.
